# Coordinated locomotor asymmetries and body mechanics shape steady-state quadrupedal turning

**DOI:** 10.64898/2026.12.23.776474

**Authors:** Andrew B. Lockhart, Shravan Tata Ramalingasetty, Andrea Giorgi, Audrey Leonard, Miguel A. Parrilla, Sergey N. Markin, Natalia A. Shevtsova, Shinya Aoi, Ilya A. Rybak, Jessica Ausborn, Julien Bouvier, Simon M. Danner

## Abstract

Turning is a fundamental component of locomotion, yet how neural turning commands are translated into changes in movement direction remains poorly understood. Here, we developed a simulation-based neurorobotic quadrupedal model integrating coupled oscillators, sensory feedback, and body mechanics to investigate steady-state turning. We imposed left–right asymmetries in feedforward control parameters (temporal: intrinsic frequency and duty factor; and spatial: trajectory length, mediolateral foot placement, and body bending), then measured the resulting gait asymmetries and turning curvature. Asymmetries in temporal control parameters produced limited turning and destabilized locomotion at larger asymmetries, whereas asymmetries in spatial control parameters enabled tighter turns. Mediolateral foot placement generated the tightest turns, approaching in-place rotation. Notably, a single imposed control asymmetry also generated additional gait asymmetries through interactions between the controller, sensory feedback, and body. Optimized combinations of control parameter asymmetries improved stability relative to individual asymmetries, and the optimal combinations varied with curvature. Consistent with the model results, kinematic analysis of mice during approximately steady-state turning revealed weak or absent temporal gait asymmetries together with more pronounced spatial limb asymmetries and body bending. Together, our results suggest that stable steady-state turning relies on curvature-dependent combinations of control parameter asymmetries and that interactions among neural control, sensory feedback, and biomechanics can give rise to observed gait asymmetries that need not be independently controlled.

## Introduction

Turning is a fundamental component of locomotion, enabling animals to navigate complex environments, avoid obstacles, and pursue goals while in motion. Understanding how neural control and body mechanics interact to generate turning while maintaining locomotor stability is therefore essential for explaining natural locomotor behavior.

While substantial progress has been made in elucidating the neural control of straight locomotion in mammals (Grillner, 1981; Kiehn, 2016), recent studies have also identified brainstem populations involved in controlling turning (Cregg et al., 2020, 2024; Usseglio et al., 2020; Juárez Tello et al., 2024; Lemieux et al., 2024). Spinal locomotor circuits coordinate rhythmic limb activity, including flexor–extensor alternation and interlimb coordination, and generate the motor output driving limb movements (McCrea and Rybak, 2008; Rybak et al., 2015; Danner et al., 2017; Frigon, 2017). However, how left–right asymmetries in locomotor control contribute to turning and influence locomotor stability remains poorly understood.

At the biomechanical level, turning requires the generation of forces and moments that redirect the body. In symmetric locomotion, yaw moments generated by the left and right limbs cancel on average, preventing a systematic turning tendency. Left–right locomotor asymmetries can break this symmetry and enable turning. Indeed, several such asymmetries have been observed during turning, including left–right differences of duty factor, stride length, and mediolateral foot placement, as well as lateral body bending (Courtine and Schieppati, 2003; Walter, 2003; Clayton and Sha, 2006; Gruntman et al., 2007; Cregg et al., 2020; Usseglio et al., 2020). Yet, their presence alone does not establish that each individual asymmetry contributes causally to turning, nor that each reflects a corresponding left–right asymmetry in the underlying neural control. Locomotion emerges from closed-loop interactions between central neural control, musculoskeletal mechanics, and peripheral sensory feedback from the limbs and environment (Rossignol et al., 2006; Kiehn, 2016; Frigon et al., 2021). As a result, an imposed asymmetry in a single locomotor control parameter can induce additional gait asymmetries through sensorimotor and biomechanical interactions.

This interdependence between locomotor control and the resulting gait makes it difficult to infer the underlying neural control from observed gait asymmetries, and to determine how individual control asymmetries contribute to turning when acting alone or in combination. To address this, we developed a simulation-based neurorobotic model that captures essential interactions between rhythmic limb coordination, body mechanics, and sensory feedback. The model allows systematic manipulation of left–right asymmetries in feedforward locomotor control parameters, while the resulting gait asymmetries emerge from the model’s closed-loop dynamics. Using this framework, we systematically examine how distinct locomotor control asymmetries contribute to steady-state turning. Specifically, we investigate asymmetries in temporal control parameters (intrinsic oscillator frequency and duty factor), and spatial control parameters governing limb movements (trajectory length and mediolateral foot placement) as well as lateral body bending.

We show in the neurorobotic model that locomotor control parameter asymmetries differ in how effectively they generate turning: temporal control asymmetries produce limited turning and can destabilize locomotion, whereas spatial control asymmetries of the limbs and trunk generate tighter and more stable steady-state turning. We further show that sensorimotor and biomechanical interactions generate additional gait asymmetries and that combining multiple control parameter asymmetries improves locomotor stability, with optimal combinations depending on turning curvature. Finally, we recorded three-dimensional kinematics of mice during approximately steady-state turning and found similarly weak temporal and more pronounced spatial gait asymmetries, supporting the behavioral relevance of the model results. Together, these findings suggest that stable steady-state turning can be achieved through coordinated spatial modulation of locomotion while largely preserving temporal coordination, and that observed gait asymmetries need not reflect independently specified neural control signals.

## Results

### Quadrupedal robot model and control architecture

To investigate how imposed feedforward control asymmetries interact with biomechanics and feedback to generate steady-state turning, we developed a simulation-based neurorobotic model (Figure 1) that captures essential interactions between central locomotor control, body mechanics, and sensory feedback. The model represents an abstract quadruped with four identical limbs and an actively bendable spine, allowing mediolateral body bending. The model is anatomically abstract but preserves the key mechanical and control degrees of freedom required to systematically examine how left–right asymmetries in locomotor control parameters generate turning. We distinguish imposed asymmetries in feedforward control parameters from the gait asymmetries measured after the controller interacts with sensory feedback and body mechanics. In the simulations, a turning strategy denotes an imposed control asymmetry or a combination of control asymmetries. All simulations were performed using the PyBullet physics engine (Coumans and Bai, 2016).

**Figure 1.**
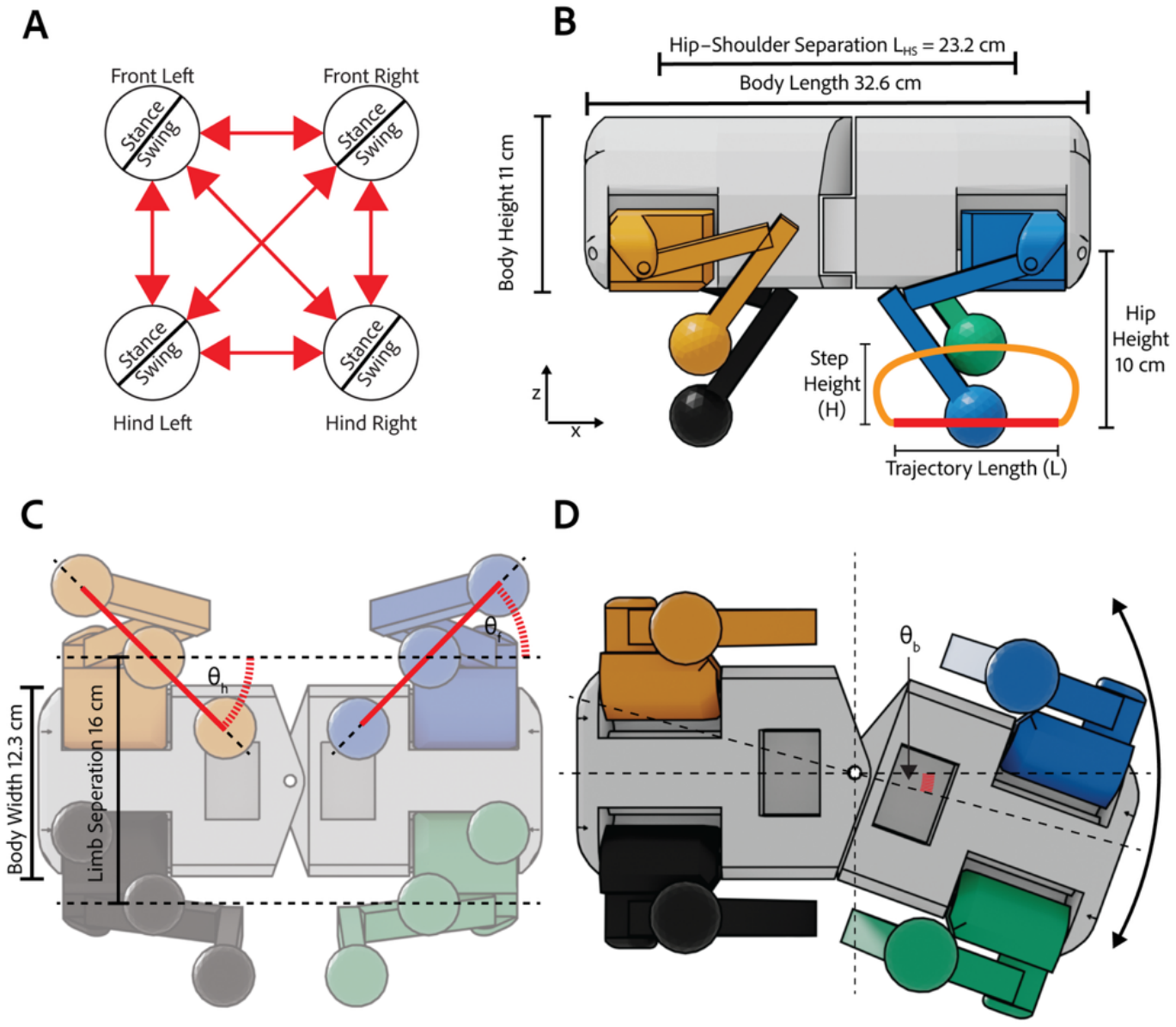
Neurorobotic model and locomotor control architecture. **A**: Locomotion is generated by four coupled phase oscillators, one per limb. Coupling terms between the oscillators determine interlimb coordination. **B**: Each oscillator phase drives a parameterized swing–stance foot target trajectory (orange and red lines, indicating swing and stance, respectively) defined in body coordinates and executed via inverse kinematics of multi-joint limbs. Foot target trajectories are specified by geometric and temporal parameters, including trajectory length, step height, and duty factor. **C**: Mediolateral foot placement is implemented by rotating target foot trajectories in the horizontal plane by an angle θ, with independent control of forelimbs (θ_f_) and hindlimbs (θ_h_). **D**: Active body bending is modeled as an actuated relative rotation θ_b_ about the vertical axis between the fore and hind body segments, altering overall body geometry and limb orientation while preserving local target-trajectory geometry.

Locomotion is generated by a compact control architecture consisting of four coupled phase oscillators, one per limb (Figure 1A), in line with the proposed organization in mammals (Frigon, 2017). These oscillators generate rhythmic limb movements, and their coupling promotes interlimb phase relationships that are further shaped by sensory feedback. For each limb, the oscillator phase drives a parameterized swing–stance target foot trajectory defined in body coordinates and executed via inverse kinematics (Figure 1B). Foot trajectories are specified by a small set of temporal and spatial feedforward locomotor control parameters, including duty factor, trajectory length, and step height. Mediolateral foot placement is implemented by rotating target foot trajectories in the horizontal plane, allowing independent control of forelimb and hindlimb placement (Figure 1C).

Beyond limb-level control, the model includes a global body-level degree of freedom through active spine bending. Body bending is implemented as a relative rotation between the fore and hind body segments, altering overall body geometry and limb orientation while leaving local target-trajectory geometry unchanged (Figure 1D). This provides an additional body geometry control mechanism by which turning can be generated without directly modifying limb-level temporal or spatial locomotor control parameters.

In addition to feedforward control, the model incorporates two biologically inspired sensory feedback pathways that modulate oscillator phase progression in a phase-dependent manner (Figure 2). Limb (hyper-)extension feedback is derived from the proximal joint angle (hip or shoulder) and acts primarily during stance, accelerating phase progression when the limb becomes sufficiently extended and promoting the transition from stance to swing (Figure 2A) (Pearson, 2008). Load-dependent feedback is derived from limb–ground interaction forces and slows phase progression during stance when a limb is heavily loaded, delaying the stance-to-swing transition and enhancing weight support, while unloading facilitates progression toward swing (Duysens and Pearson, 1980; Pearson, 2008). During swing phase, the load-dependent feedback has the opposite effect by speeding up phase progression and reducing the time to swing-to-stance transition (Figure 2B). The timing and sign of both feedback effects are governed by phase-response curves chosen to qualitatively reproduce experimentally observed, state-dependent sensory influences on locomotor timing (Duysens, 1977; Schomburg et al., 1998), consistent with previous computational modeling approaches (Markin et al., 2010; Fujiki et al., 2019; Kim et al., 2022). Together with the coupled oscillators and trajectory-based limb control (Figure 1), these feedback mechanisms are designed to stabilize locomotion and support robust interaction with the environment.

**Figure 2.**
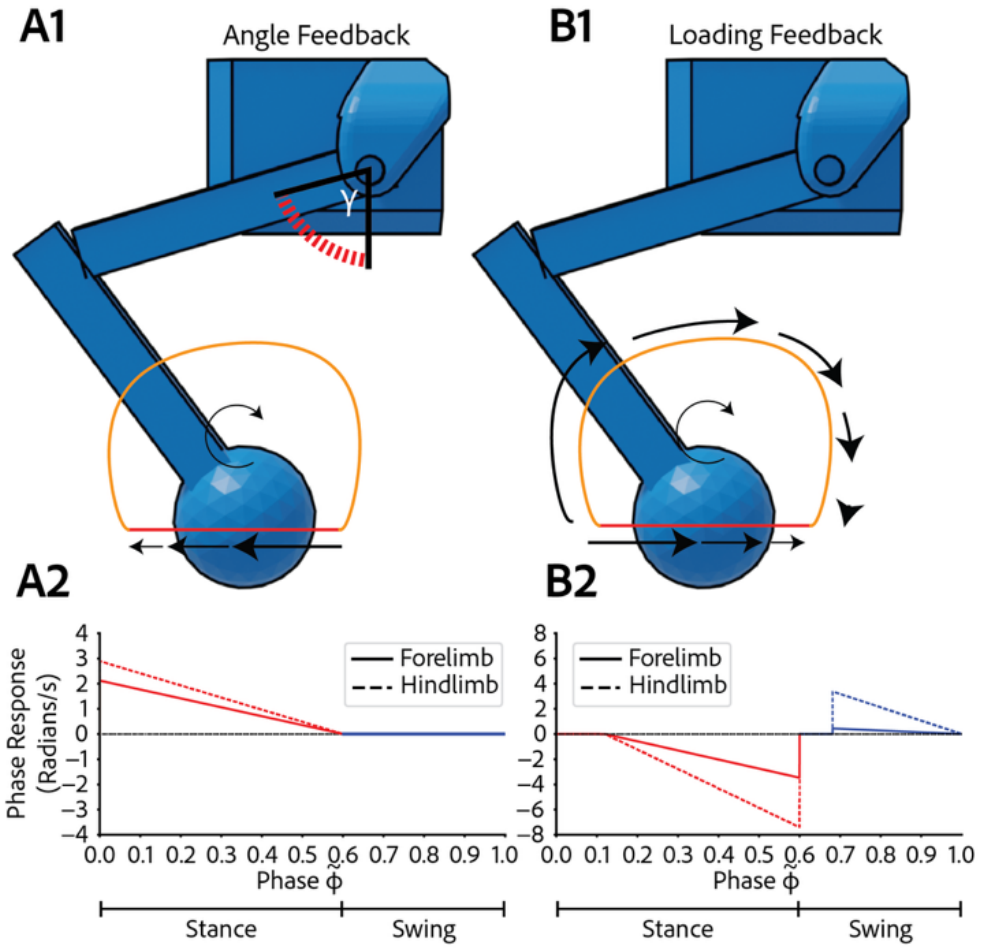
Sensory feedback mechanisms and optimized phase response profiles. **A1, B1**: Schematic illustration of the implemented sensory feedback mechanisms. Small, curved arrows within the foot trajectories indicate the direction of oscillator phase progression; surrounding arrows indicate feedback-induced phase advances (same direction) or delays (opposite direction). **A1**: Angle feedback based on the proximal joint angle γ (hip/shoulder). **B1**: Loading feedback based on the vertical component of the foot–ground interaction force. **A2, B2**: Corresponding optimized phase response curves for angle feedback (**A2**) and ground reaction force feedback (**B2**). Solid and dashed lines indicate forelimb and hindlimb responses, respectively; red and blue indicate stance and swing. 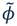 is the normalized phase of the corresponding phase oscillator. Angle feedback advances phase during stance when the joint angle exceeds the cutoff. Loading feedback delays phase progression during stance and advances phase during swing when vertical force exceeds the cutoff.

### Forward locomotion under symmetric conditions

Before investigating how locomotor control parameter asymmetries generate turning, we first established a baseline model exhibiting stable forward locomotion under symmetric conditions. We therefore used an optimization procedure (see Methods) to identify a set of feedforward and feedback control parameters that support robust straight-line locomotion. These parameters included oscillator frequency and coupling terms, limb trajectory parameters, and parameters governing phase-dependent sensory modulation (see Methods for details). Corresponding left and right control parameters were constrained to be identical, and the feedforward body bending angle was set to zero. The parameterization of the feedback phase-response curves identified by the optimization is illustrated in Figure 2A2, B2; all optimized parameters are listed in the methods section.

Locomotor characteristics of the optimized system during straight forward locomotion are shown in Figure 3. The model produced a lateral-sequence walk, defined as a four-beat gait with stance durations longer than swing durations (duty factor: forelimbs: 0.69, hindlimbs: 0.66), in which a hindlimb step is followed by a step of its ipsilateral forelimb, then the contralateral hindlimb, and the contralateral forelimb (Figure 3A,B). This is the predominant walking gait in mice and rats (Bellardita and Kiehn, 2015; Lemieux et al., 2016; Danner et al., 2023). Locomotion occurred at an average forward velocity of 36 cm/s (± 6×10^−5^, n=10). Interestingly, the lateral-sequence walk was produced even though the optimized oscillator coupling terms promote trot-like interlimb coordination; interactions between body mechanics and afferent feedback acting on the oscillators modulate the effective coordination imposed by the interlimb coupling terms.

**Figure 3.**
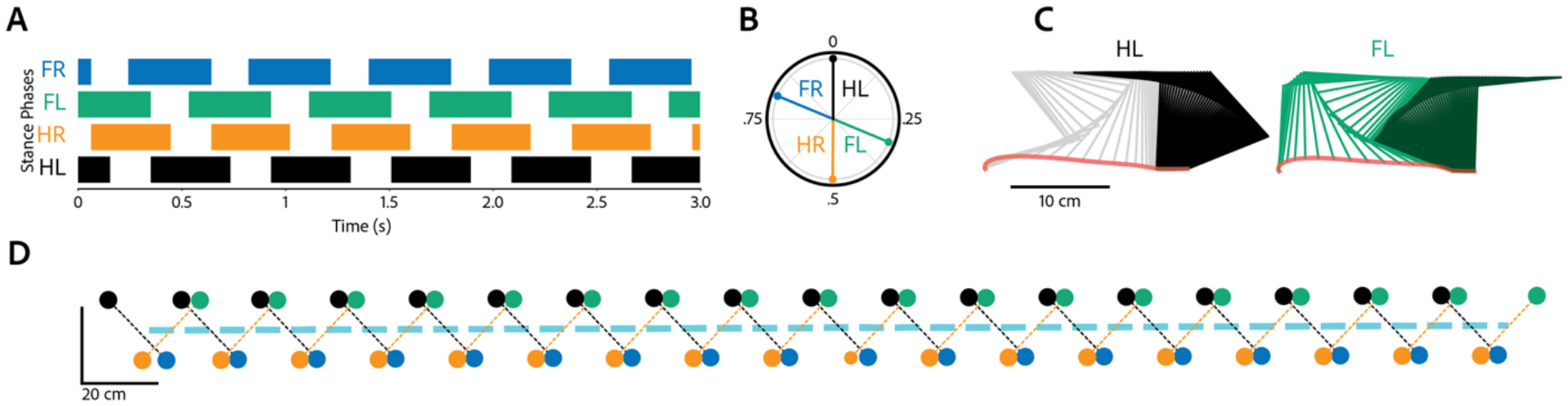
Locomotor characteristics during forward locomotion. **A**: Gait diagram showing stance phases of each limb during straight forward locomotion using the optimized parameter set. **B**: Phase diagram showing mean normalized interlimb phase differences relative to the left hind limb (n = 42 step cycles). Arm length indicates the consistency of the phase relationship, with longer arms reflecting lower variability across steps. **C**: Stick diagram illustrating limb kinematics during one step cycle for the left hindlimb (left, black) and left forelimb (right, green). Lighter sticks represent swing phase, while darker sticks indicate stance phase. The red curve traces the foot reference point (center of the distal limb sphere) over the step cycle. **D**: Footfall pattern and center of mass trajectory during straight forward locomotion (center of mass: dotted blue line; footfalls: circles with same colors as in **A**; remaining dotted lines connect foot positions of diagonal limbs). FR: fore right limb, blue; FL: fore left limb, green; HR: hind right limb, orange; HL: hind left limb, black.

The gait pattern was stable with little variability between steps and highly consistent phase differences (Figure 3A,B). Stick diagrams of limb kinematics (Figure 3C) illustrate smooth and repeatable swing–stance transitions, and the resulting footfall pattern and center-of-mass trajectory (Figure 3D) indicate stable forward progression with minimal lateral deviation.

To quantify straightness of locomotion, we computed a straightness index defined as the ratio of the total path length to the straight-line distance between the start and end points, where a value of 1 corresponds to perfectly straight motion. Across repeated 100-s simulations (n=10), this index was 1.0003 (±1.5×10^−5^), indicating minimal deviation from a straight path. Given an average forward speed of 36 cm/s, this corresponds to a travel distance of 36 m with about 1 cm excess path length relative to a straight-line distance. Thus, the system consistently traveled along a straight line with symmetric control parameters. This optimized forward-locomotion regime serves as the baseline from which asymmetries in control parameters are introduced in the following sections to investigate turning strategies.

### Steady-state turning generated by individual control parameter asymmetries

To quantify how asymmetries in individual control parameters generate steady-state turning, we systematically introduced left–right asymmetries into distinct classes of feedforward control parameters. Intrinsic oscillator frequency, duty factor, and trajectory length (Figure 1B) were varied using a log left–right ratio, implemented by proportionally decreasing the parameter on one side while increasing it on the other, with the log ratio changed in steps of ±0.005. In contrast, mediolateral foot placement and body-level geometry were adjusted by ramping the respective angle in steps of ±1°. For limb-specific manipulations, asymmetries were applied to both forelimbs and hindlimbs, to forelimbs only, or to hindlimbs only. Each asymmetry was varied in both directions until locomotion failed (defined as ground contact of any limb during the central 20%–80% of its swing phase). At each asymmetry level, locomotion was simulated for 50 s plus a small random duration (variance 0.5 s), and turning curvature was computed from the final 25 s of each simulation to ensure steady-state behavior. Each sweep was repeated 10 times. For further details see Methods.

Results are presented in Figures 4 and 5. For each locomotor control parameter asymmetry, the first row shows steady-state normalized turning curvature (*κL*_*HS*_), a dimensionless measure of turning sharpness obtained by multiplying curvature (*κ* = inverse turning radius) by the hip–shoulder separation (*L*_*HS*_; Figure 1B), as a function of parameter asymmetry or angle; the second row illustrates representative locomotor behavior at 80% of the achievable asymmetry, and the third row shows failure of locomotion at larger asymmetries.

**Figure 4.**
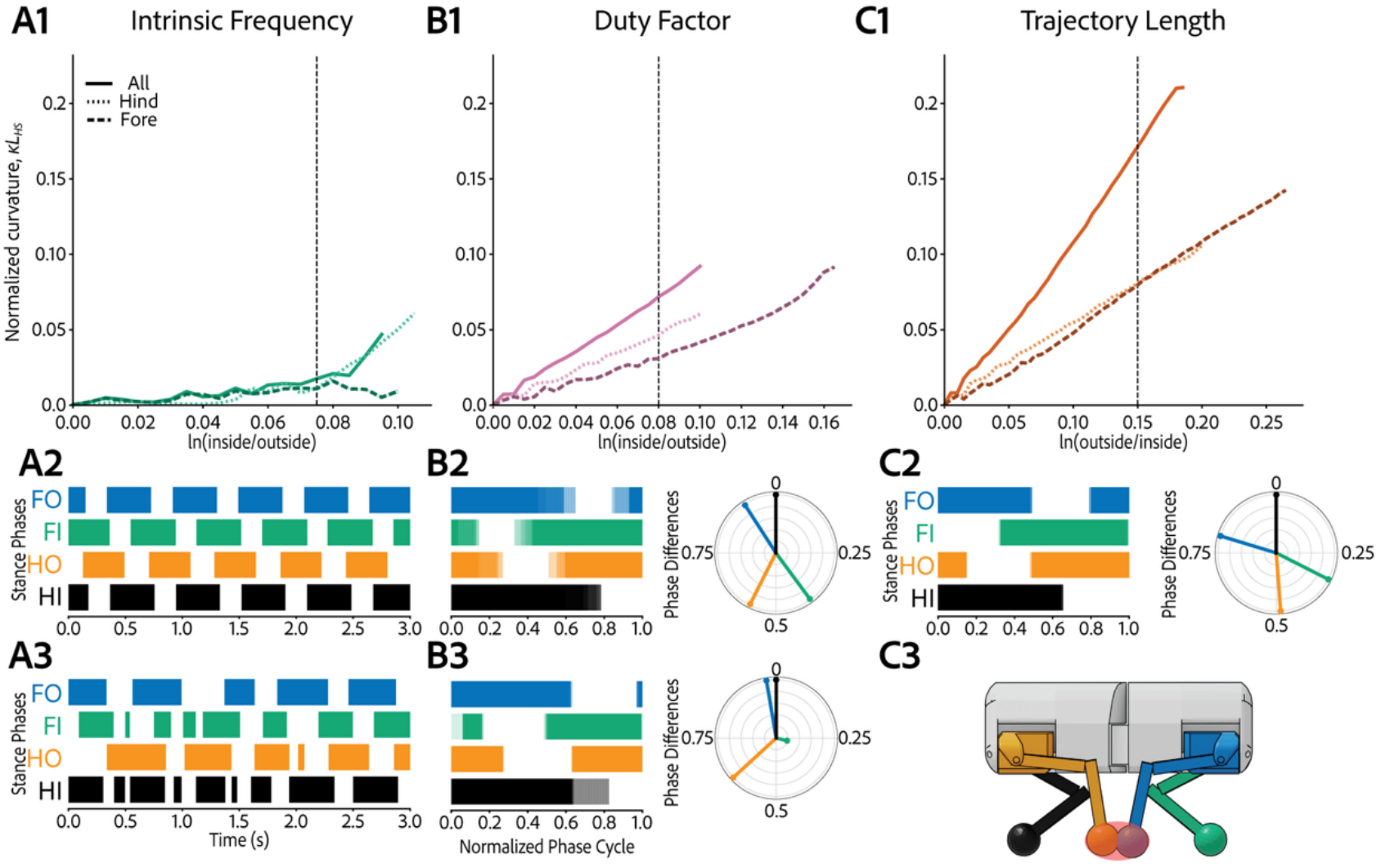
Steady-state turning generated by imposed asymmetries in intrinsic frequency (A), prescribed duty factor (B), and target trajectory length (C). **A1**–**C1:** Parameter sweeps of asymmetry magnitude for intrinsic frequency (**A1**), duty factor (**B1**), and trajectory length (**C1**), showing the resulting steady-state normalized turning curvature (κL_HS_, where κ = 1/radius and L_HS_ is the hip–shoulder separation) until failure (defined as ground contact during central 20%–80% of swing). Values represent the mean normalized curvature across 10 trials, with asymmetry applied in both directions. Solid lines denote modulation applied to both forelimbs and hindlimbs, whereas dashed and dotted lines indicate forelimb-only and hindlimb-only modulation, respectively. Vertical dashed lines indicate 80% of the maximal asymmetry before failure, for which representative gait patterns are shown in **A2, B2, C2**. The horizontal axes show imposed control parameter asymmetries; the stance diagrams and interlimb phase differences in the lower panels describe the resulting gait. **A2**: Example 3-s bout of stance phases at 80% max. asymmetry for intrinsic frequency modulation. **B2, C2**: Stance probability over one normalized cycle at 80% asymmetry for duty factor (**B2**) and trajectory length (**C2**), with color intensity reflecting the proportion of samples in which the limb was in stance, and corresponding normalized phase differences shown in circular plots. **A3**– **C3**: Failure modes at higher asymmetries. **A3**: Loss of phase locking and overlapping swing phases during intrinsic frequency modulation. **B3**: The fragmented stance phase of the inside forelimb suggests premature re-touchdown. **C3**: Mechanical collision between homolateral limbs on the outside of the turn during trajectory length modulation. Turning occurred toward the side with the higher intrinsic frequency (**A**), higher prescribed duty factor (**B**), or shorter target trajectory length (**C**). FO: outside forelimb (right), blue; FI: inside forelimb (left), green; HO: outside hindlimb (right), orange; HI: inside hindlimb (left), black.

**Figure 5.**
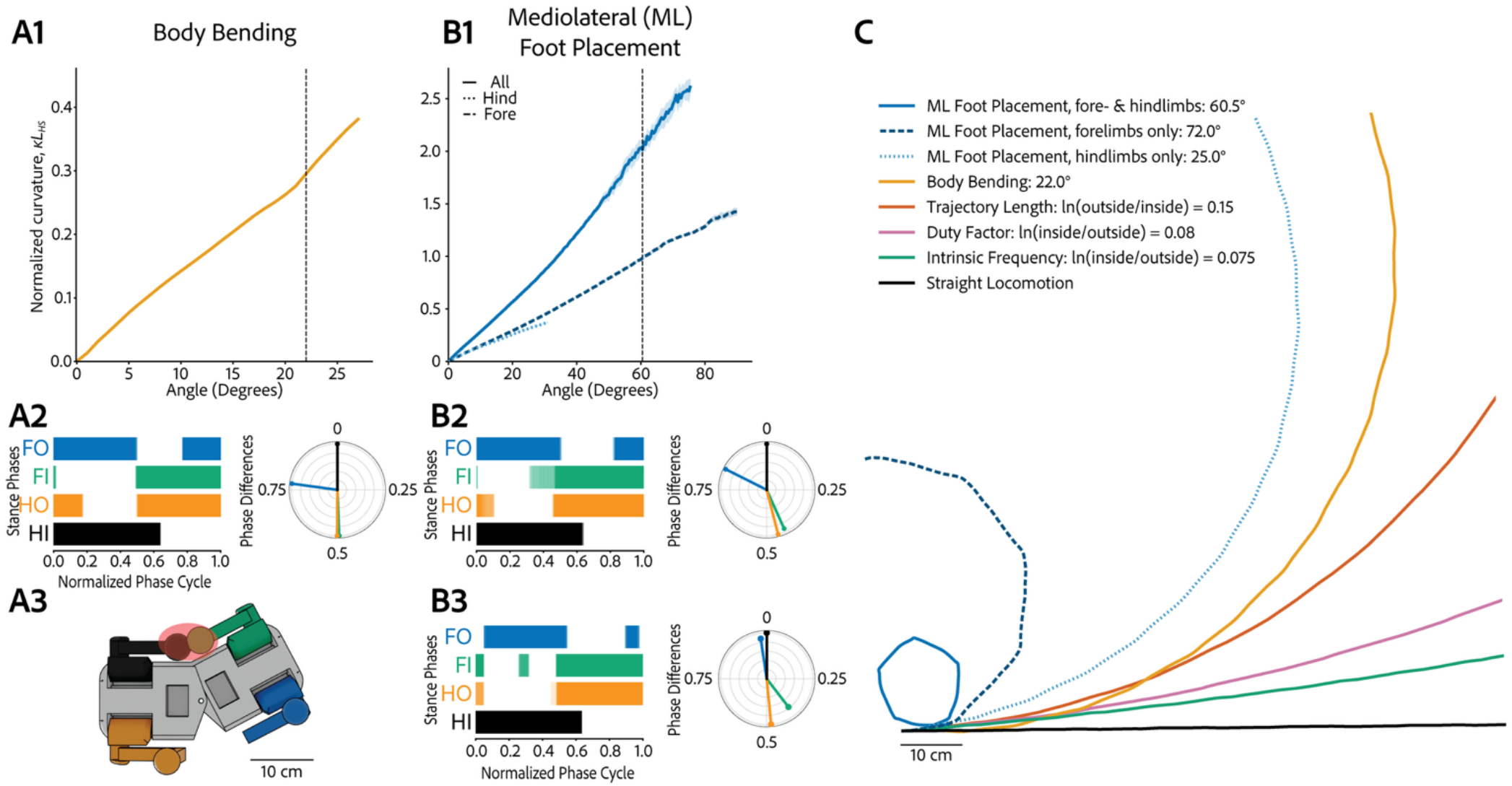
Steady-state turning generated by prescribed body angle and mediolateral foot placement angle. **A1**–**B1**: Parameter sweeps of body angle (**A1**) and mediolateral foot placement angle (**B1**), showing the resulting steady-state turning curvature (κL_HS_, where κ = 1/radius and L_HS_ is the hip–shoulder separation) until failure (defined as ground contact or mechanical instability). Values represent the mean normalized curvature across 10 trials, with asymmetry applied in both directions; shaded areas indicate standard deviation. In **B1**, solid lines denote mediolateral angle applied to both forelimbs and hindlimbs, whereas dashed and dotted lines indicate forelimb-only and hindlimb-only modulation, respectively. Vertical dashed lines indicate 80% parameter magnitude before failure, for which representative gait patterns are shown below. **A2, B2**: Stance probability over one normalized cycle at 80% asymmetry for body angle (**A2**) and mediolateral foot placement (**B2**), with color reflecting the proportion of samples in which the limb was in stance, and corresponding average normalized phase differences shown in circular plots. **A3**: Failure mode for body angle modulation, showing a fall caused by collision of the inside limbs. **B3**: Representative gait at high asymmetry for mediolateral foot placement illustrating the onset of failure. **C**: Center-of-mass trajectories for all turning strategies at 80% of their maximal achievable asymmetry, demonstrating the range of turning curvatures generated by each control mechanism. FO: outside forelimb (right), blue; FI: inside forelimb (left), green; HO: outside hindlimb (right), orange; HI: inside hindlimb (left), black.

#### Intrinsic oscillator frequency

In mice, activation of Chx10^+^ neurons in the gigantocellular nucleus (Gi), a population implicated in turning, can reduce locomotor frequency (Bouvier et al., 2015; Cregg et al., 2020; Leiras et al., 2022). It is therefore possible that a unilateral activation of these neurons induces asymmetric modulation of spinal locomotor oscillator frequency, potentially contributing to turning (Oueghlani et al., 2018; Cregg et al., 2020). We hence investigated in simulation whether left–right asymmetries in intrinsic oscillator frequency alone could generate steady-state turning. We found that such asymmetries generated only weak turning towards the side with the higher intrinsic frequency, with a maximal normalized curvature of approximately 0.05 (Figure 4A1). Moreover, locomotion remained stable only over a narrow range of asymmetry values, with failure occurring at log frequency-asymmetry ratios of approximately ±0.1. These observations were consistent whether frequency asymmetry was applied to both forelimbs and hindlimbs, to the forelimbs only, or to the hindlimbs only, with only minor differences between conditions (Figure 4A1). Within this limited range of frequency asymmetries, interlimb coupling terms were sufficient to preserve stable phase relationships between left and right oscillators despite the asymmetric drive, resulting in coordinated stepping and stable, albeit weak, turning (Figure 4A2, Video 1).

At larger intrinsic-frequency asymmetries, locomotion failed due to a breakdown of left–right coordination. Specifically, the frequency mismatch exceeded the range over which interlimb coupling could maintain stable phase relationships between the left and right oscillators. In this regime, oscillators on opposite sides could enter swing-related phases simultaneously. Consequently, a limb could lift off while a limb on the opposite side was still in swing, resulting in overlapping swing phases (Figure 4A3). Because the model operated in a statically stable walking regime, these overlaps disrupted the required ground-support pattern, ultimately leading to loss of stability and locomotor failure.

#### Duty factor

Humans and horses walking along curved paths exhibit higher duty factors in the limbs on the inside of the turn (Courtine and Schieppati, 2003; Logan et al., 2023). Thus, we investigated to what extent left–right asymmetries in feedforward duty factor control could generate steady-state turning. Such duty factor asymmetries generated stronger steady-state turning than intrinsic-frequency asymmetry, with turning curvature increasing progressively as asymmetry increased (Figure 4B1). When duty factor asymmetry was applied to both forelimbs and hindlimbs, or to only the forelimbs, normalized curvature reached approximately 0.09, whereas applying asymmetry to the hindlimbs only produced a lower maximal normalized curvature of approximately 0.07. In all cases, turning occurred toward the side with the longer prescribed duty factor.

Although the feedforward control biased the inside limbs toward longer stance phase durations, interactions between body mechanics and interlimb coupling distorted the resulting gait pattern, such that the measured duty factor of the outside limbs also increased (Figure 4B2, Video 2). At submaximal (80%) asymmetries (Figure 4B2), stance remained continuous with a single ground contact per cycle, but left–right phase relationships deviated from strict alternation and became increasingly asymmetric, with diagonal limbs shifting toward in-phase coordination. At larger asymmetries (Figure 4B3), this coordination broke down: the inside forelimb exhibited a fragmented stance pattern with two distinct ground contacts within a cycle, consistent with premature re-touchdown. These disruptions reflected a loss of stable phase relationships and led to poorly timed limb support and locomotor failure.

Because duty factor was altered without changing the target limb trajectory length, imposed duty factor asymmetries necessarily resulted in differences in (target) limb progression speed through the step cycle, with longer duty factors corresponding to slower progression and shorter duty factors to faster progression. This coupling between duty factor and limb speed may introduce artifacts that contribute to the observed changes in interlimb timing at larger asymmetries.

#### Foot-trajectory length

Both natural and brainstem stimulation-induced turns are generally associated with longer stride lengths on the outside than on the inside (Pycock, 1980; Cregg et al., 2020). However, a longer stride length measured relative to the ground does not necessarily imply a larger forward–backward movement of the foot relative to the body, as the outside and inside limbs follow paths of different radii during turning. We therefore investigated whether left–right asymmetries in target foot-trajectory length, defined as the anteroposterior excursion prescribed for each foot relative to the body, can themselves generate turning (Figure 1B). These asymmetries generated robust steady-state turning toward the side with the shorter trajectory length (Figure 4C1). This manipulation produced stronger turning than the temporal control asymmetries in prescribed duty factor or intrinsic frequency. Turning curvature increased approximately linearly with the logarithm of the outside-to-inside trajectory length ratio. When trajectory length asymmetry was applied to both forelimbs and hindlimbs, maximal normalized turning curvatures reached approximately 0.21. Applying trajectory length asymmetry to the forelimbs only or hindlimbs only resulted in lower maximal normalized curvatures of approximately 0.14 and 0.1, respectively. Thus, distributing asymmetry across both limb pairs was most effective for generating turning, followed by forelimb-only and then hindlimb-only implementations.

Altering trajectory length asymmetry also influenced interlimb coordination, although these effects were modest compared to those observed with duty-factor asymmetries. At 80% of the maximal achievable asymmetry (Figure 4C2, Video 3), stance diagrams and phase relationships revealed a small, almost negligible, deviation from perfect left–right alternation in the hindlimbs, such that touchdown of the outside hindlimb followed that of the inside hindlimb more closely than under symmetric conditions. A corresponding shift in the opposite direction was observed for left–right forelimb coordination. Despite these changes, overall interlimb phase relationships remained relatively close to those observed during straight locomotion (Figure 3).

Failure at larger trajectory length asymmetries occurred when the outside forelimb and hindlimb collided near the end of outside-forelimb stance and the swing-to-stance transition of the outside hindlimb (Figure 4C3). Thus, while trajectory length asymmetry is an effective strategy for generating steady-state turning with minimal disruption to interlimb timing, its limits are imposed primarily by mechanical interference rather than a breakdown of rhythmic coordination.

#### Body bending

Unilateral activation of turning-related Chx10^+^ Gi neurons can also cause the trunk and neck to bend toward the turn (Cregg et al., 2020; Usseglio et al., 2020). Thus, we investigated to what extent mediolateral body bending could generate steady-state turning. Body bending was implemented as a relative rotation between the fore and hind body segments (Figure 1D), which preserved the local alignment of limb trajectories with their respective body segments while introducing an angular offset between forelimb and hindlimb trajectories in global space. We found that body bending generated robust steady-state turning, with turning curvature increasing approximately linearly with bending angle over the explored range (Figure 5A1). The model turned toward the side of body bending. Compared with the other strategies we explored above, body bending supported tighter turning, with maximal achievable normalized curvature of approximately 0.38.

At 80% of the maximal feasible bending angle (Figure 5A2, Video 4), interlimb coordination was altered in a limb-pair–specific manner. Left–right alternation of the hindlimbs was preserved, whereas forelimb coordination exhibited a systematic shift in relative phase. Specifically, the phase lag between outside and inside forelimb touchdown increased from 0.5 during straight locomotion to approximately 0.75, with the inside forelimb touching down about one quarter cycle later (Figure 3B, 5A2). In contrast, the timing of inside-forelimb liftoff remained largely unchanged. This delayed touchdown with preserved liftoff timing resulted in a reduced measured duty factor of the inside forelimb. Failure at larger bending angles occurred when the inside forelimb and inside hindlimb collided near the end of inside-forelimb stance and the swing-to-stance transition of the inside hindlimb (Figure 5A3).

Overall, body bending represents an effective turning strategy that primarily exploits body-level geometry, with coordination changes emerging as a secondary consequence at higher curvatures.

#### Mediolateral foot placement

Because mediolateral limb movements are observed during both natural turning and turning elicited by optogenetic stimulation of turn-promoting pontine neurons (Gruntman et al., 2007; Cregg et al., 2024), we investigated to what extent mediolateral foot placement could generate steady-state turning in simulation. During symmetric forward locomotion, the prescribed foot trajectories are aligned with the body’s anteroposterior axis. We introduced mediolateral components to foot movement by rotating foot trajectories in the horizontal plane relative to the body (Figure 1C). Forelimb trajectories were rotated toward the inside of the curve and hindlimb trajectories toward the outside. Mediolateral foot placement asymmetry was the most effective individual turning strategy, producing the tightest turns among all individual control parameter asymmetries examined. When applied to both forelimbs and hindlimbs, normalized curvature increased approximately linearly with rotation angle and reached values of approximately 2.6 (Figure 5B1), corresponding to turn diameters smaller than the distance between the hip and shoulder joints. At these large rotation angles, forelimb and hindlimb trajectories became nearly oppositely oriented, enabling turning that approached in-place rotation (Figure 5C).

Applying mediolateral trajectory rotation to the forelimbs only produced substantial normalized turning curvatures of approximately 1.5, exceeding those achieved by all other single-parameter manipulations except combined forelimb–hindlimb trajectory rotation. Hindlimb-only rotation yielded a normalized curvature of approximately 0.37 (Figures 4 & 5).

At 80% of the maximal feasible rotation angle (Figure 5B2, Video 5), interlimb coordination exhibited minor systematic shifts relative to straight-line locomotion. Left–right coordination in both forelimbs and hindlimbs deviated slightly from perfect alternation, and the diagonal pair comprising the inside forelimb and outside hindlimb became nearly synchronized. At extreme rotation angles of approximately 70°, premature forelimb ground contacts during swing disrupted the normal stance–swing sequence, producing two distinct stance phases occurring within a cycle (Figure 5B3).

Overall, mediolateral foot placement supported steady-state turning across the widest range of curvatures, from very wide arcs to near in-place rotation, making it the most effective and versatile individual turning strategy examined for redirecting locomotion.

#### Effect of turning on forward velocity

Forward velocity was largely invariant across strategies (<5% deviation from straight-line locomotion) at low to moderate curvatures (*κL*_HS_≲0.4; Figure 6A). Only mediolateral foot placement enabled higher curvatures and exhibited a substantial reduction in speed in that regime. This curvature-dependent speed reduction is well captured by a power-limited turning relationship, *v*(*κ*) = *v*_0_(1 + *ακ*^2^)^−1/3^ [where *κ* denotes the (non-normalized) curvature], providing an excellent fit to the data (R^2^ = 0.9975, *α* = 0.032 m^2^). The corresponding characteristic length scale 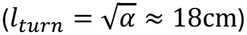 lies on the scale of the robot’s body geometry (cf. Figure 1), suggesting that forward speed declines once turning requires substantial lateral force generation relative to body-scale mechanics. Similar curvature-dependent speed scaling has been reported previously in locomotion and motor control studies (Lacquaniti et al., 1983; Vieilledent et al., 2001; Hicheur et al., 2005; Brown et al., 2021).

**Figure 6.**
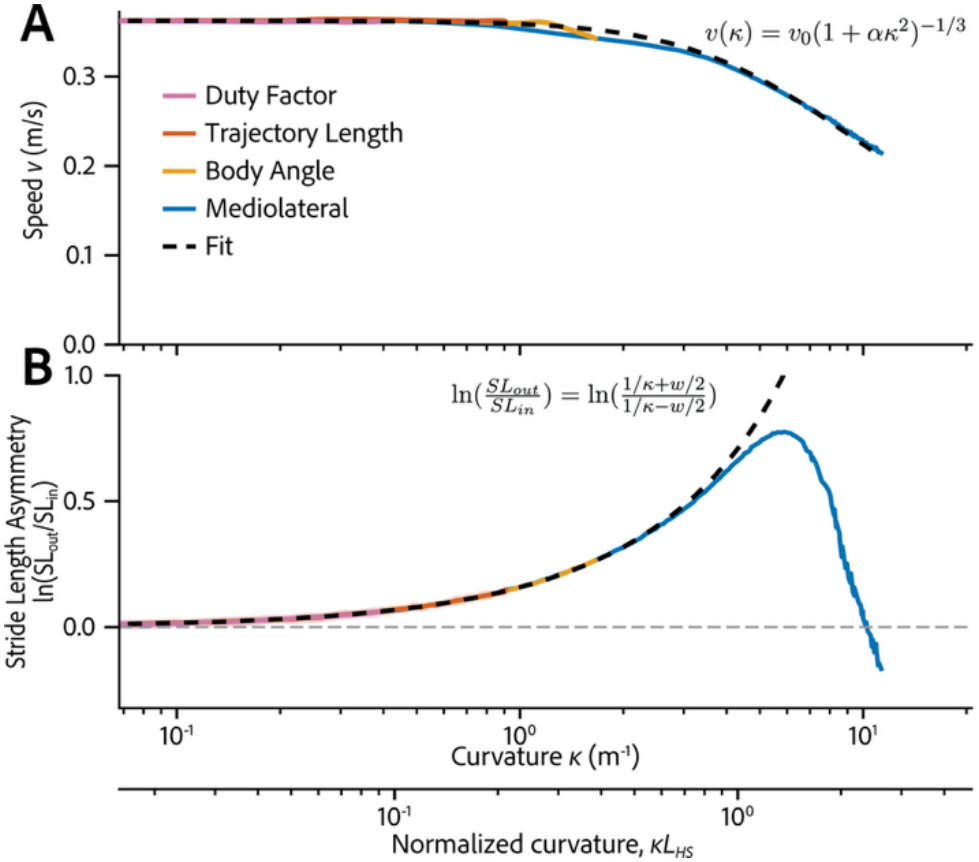
Turning geometry governs forward speed and stride-length asymmetry across control strategies. **A:** Measured forward velocity as a function of curvature (κ) for individual control parameter asymmetries (duty factor, trajectory length, body angle, mediolateral foot placement). Speed remains approximately constant at low to moderate curvature and decreases at higher κ. The dashed line shows a fit to a power-limited turning relationship. **B:** Measured ln stride-length asymmetry (outside/inside) versus curvature for individual strategies. Measured stride length asymmetries of steady-state turns resulting from all control parameter asymmetries collapse onto a common curve at low to moderate κ, consistent with a geometric prediction based on concentric paths separated by limb spacing (dashed line). Deviations from this prediction emerge at higher κ.

#### Stride-length asymmetry across control parameter manipulations

Although different individual control parameters were manipulated, all manipulations generated curved locomotion in which the outside limbs traversed a longer path than the inside limbs. Accordingly, across the curvature ranges shared by the different manipulations, all exhibited a similar relationship between curvature and stride-length asymmetry, quantified as the natural logarithm of the outside-to-inside stride length ratio (Figure 6B). Assuming equal step counts across limbs, the log ratio of stride lengths is given by the logarithm of the ratio of arc lengths of two concentric circles separated by the lateral limb spacing w, yielding 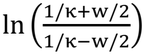. Fitting this geometric relationship to pooled fore- and hindlimb stride-length asymmetry data for *κL*_HS_ < 0.5 across all control parameter manipulations (R^2^ > 0.95 for each manipulation and limb pair, except duty-factor asymmetry: R^2^>0.77) produced an estimated w = 15.8 cm, closely matching the mediolateral limb separation of the robot (16 cm; Figure 1). The intrinsic-frequency asymmetry was not included because of its limited curvature range. The lower fit for the duty-factor asymmetry likely reflects the limited curvature range and corresponding low variance.

For *κL*_HS_ ≳ 0.5, however, the geometric model progressively overpredicted stride-length asymmetry, with the divergence increasing at higher curvatures. This divergence indicates that the assumptions underlying the geometric approximation no longer adequately describe the foot trajectories during tight turns.

Overall, these results show that stride-length asymmetry is largely determined by turning geometry rather than the specific control parameter asymmetry imposed, with departures from the geometric prediction confined to tight turns.

### Optimized combinations of control parameter asymmetries improve locomotor stability

While mediolateral foot placement alone can generate turning across the full range of curvatures, animals are unlikely to rely on a single control parameter asymmetry in isolation. Instead, multiple turning mechanisms are likely combined (Pycock, 1980; Cregg et al., 2020, 2024; Usseglio et al., 2020; Leiras et al., 2022; Molkov et al., 2026), which may help maintain stability, particularly as turning becomes tighter and mechanical demands increase. We therefore next asked how combinations of control parameter asymmetries can generate prescribed turning curvatures while improving locomotor stability.

To address this, we used a decomposition-based evolutionary optimization approach based on covariance matrix adaptation evolution strategy (CMA-ES) to identify combinations of control parameter asymmetries for a series of target curvatures. For each target curvature, the optimizer adjusted body bending angle, mediolateral foot placement angles (separately for forelimbs and hindlimbs), duty factor asymmetry, and trajectory length asymmetry to minimize an objective combining instability, mechanical effort, swing-phase ground contact, and a penalty favoring fewer control asymmetries, subject to penalties for falling, parameter-bound violations, and deviation from the target radius (see Methods). Instability was quantified using the average margin of stability over the analysis period. At each time point, this measure was defined as the distance by which the extrapolated center of mass lay beyond the boundary of the support region formed by the limbs in contact with the ground; positions within the support region contributed zero (Figure 7A). By minimizing this average margin of stability while satisfying curvature constraints, this approach identifies curvature-dependent combinations of control asymmetries that enhance stability for steady-state turning.

**Figure 7.**
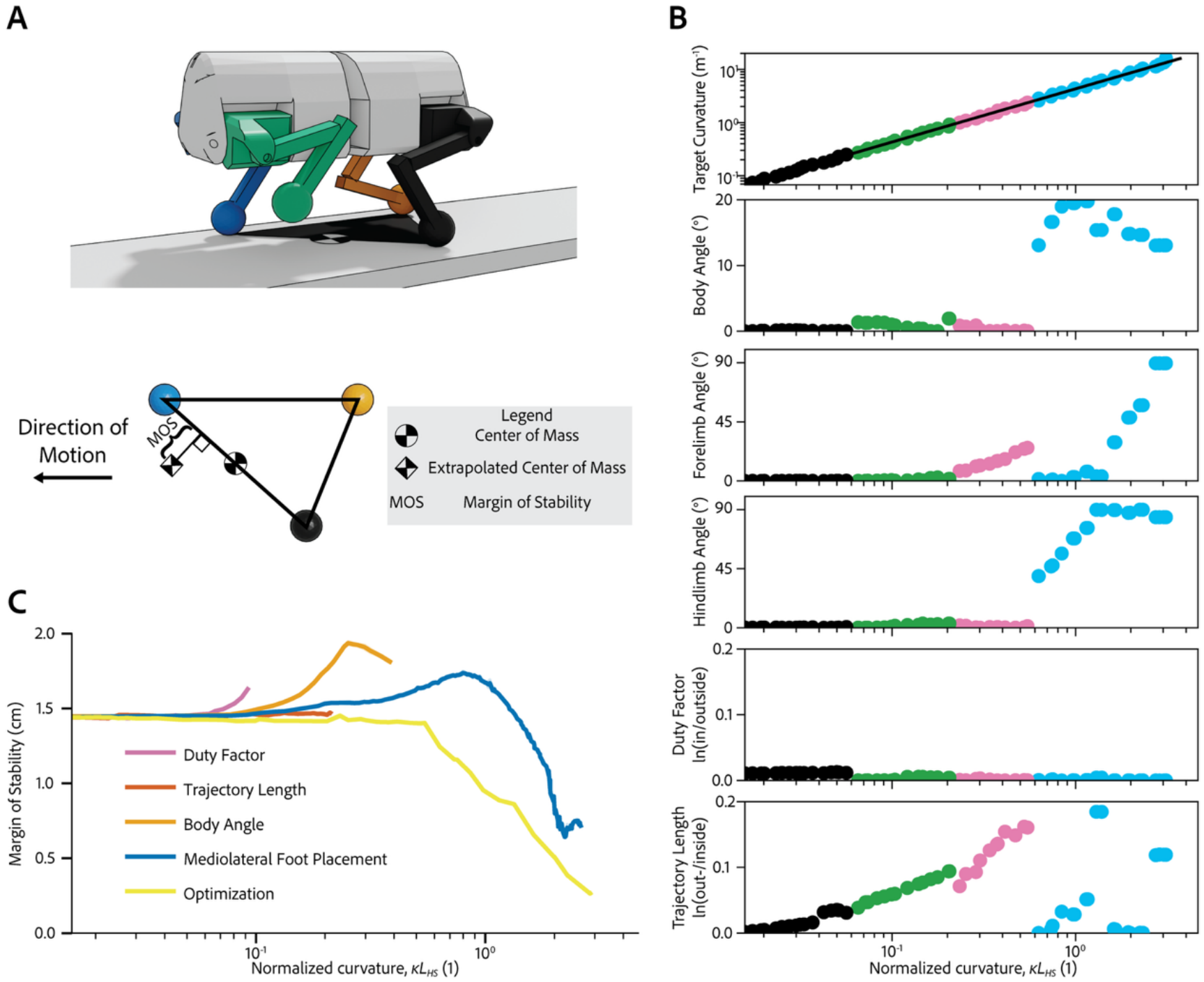
Optimized combinations of control parameter asymmetries improve stability. **A**: Definition of margin of stability (MoS): time averaged shortest distance between the extrapolated center of mass and the boundary of the support region formed by limbs in ground contact, with the distance set to zero when the extrapolated center of mass lies within the support region. **B**: The top panel shows target versus achieved steady-state curvature obtained through optimization, demonstrating accurate tracking across the full range tested. The remaining panel shows feedforward control parameter asymmetries within the optimized solutions across target curvatures. For each target curvature, the corresponding optimized parameter set is shown (body angle, forelimb mediolateral angle, hindlimb mediolateral angle, duty factor log-ratio, and trajectory length log-ratio). Colors denote clusters identified using HDBSCAN clustering with cosine distance as the metric, highlighting distinct control parameter asymmetry combinations across curvature regimes. **C**: Average margin of stability as a function of curvature for individual control parameter asymmetries and for the optimized combinations.

Figure 7 summarizes the optimization results across target curvatures. Optimized solutions closely matched the prescribed target curvatures (Figure 7B). At the same time, the mean margin of stability of optimized combinations was comparable to, or lower than, that of any single strategy across all curvatures (Figure 7C). Together, these results demonstrate that combining asymmetries in multiple control parameters enables control of turning curvature while maintaining or improving locomotor stability compared to individual control asymmetries over their overlapping curvature ranges.

The optimization revealed a structured progression in how control parameter asymmetries are combined across curvature, with HDBSCAN clustering (cosine distance) identifying four distinct clusters of strategies ordered by increasing curvature (Figure 7B). At low curvatures (black cluster; Video 6), turning relies primarily on a small duty factor asymmetry together with a gradual increase in trajectory length asymmetry, while body bending and mediolateral foot placement remain negligible. At slightly higher curvatures, a second cluster emerges (green; Video 6), characterized by modest recruitment of body bending alongside further increases in trajectory length asymmetry, with minimal contribution of mediolateral foot placement and duty factor.

At intermediate curvatures (purple; Figure 7B, Video 6), the optimization shifts toward increased use of forelimb mediolateral foot placement, while trajectory length asymmetry continues to scale and other parameters remain negligible. At the highest curvatures (light blue cluster; Video 6), turning is dominated by body bending and mediolateral foot placement, with hindlimb mediolateral angles recruited first, followed by coordinated use of both hindlimb and forelimb mediolateral foot placement. In this regime, duty factor and trajectory length asymmetry are largely suppressed, with only occasional larger values, indicating a transition to body- and geometry-dominated turning strategies.

Together, these results reveal a curvature-dependent progression from small temporal and trajectory-based spatial control strategies at wide turns to body-level geometry and mediolateral spatial strategies at the tightest ones.

### Turning with dynamically varying curvature and direction

Combinations of control parameter asymmetries were optimized for steady-state turning. Next, we investigated whether these combinations could accommodate changes in turning curvature and direction during locomotion. We prescribed a smoothly varying target curvature, selecting the corresponding optimized control parameters at each time point and linearly interpolating between neighboring solutions when necessary. In this demonstration, the simulated quadruped successfully traversed a complex environment requiring both wide and tight turns in either direction (Video 7). These results indicate that the steady-state optimized solutions can also support locomotion with dynamically changing curvature and turning direction without additional optimization.

### The physical robot qualitatively reproduces simulated turns

To assess transfer of the control framework to hardware, we implemented a feedforward version of the same control framework on a physical quadrupedal robot. Although the physical robot exhibited slip and unmodeled dynamics, each individual spatial locomotor control parameter asymmetry produced reliable turning in the same direction as the model, with mediolateral limb movement generating the largest turning curvatures (Video 8). Importantly, the physical robot included active body bending in addition to limb-based strategies, allowing the direct experimental evaluation of the modeled spatial locomotor control parameter asymmetries.

### Steady-state turning in mice exhibits spatial gait asymmetries consistent with the model

We next sought to determine whether the locomotor asymmetries identified by the neurorobotic simulations are also observed during biological steady-state turning. For this we conducted experiments in freely moving mice that traversed a circular runway of varying diameter while three-dimensional kinematics were recorded. To approximate the steady-state conditions examined in the simulations, we restricted the analysis to turning bouts with relatively constant speed and curvature, excluding periods in which mice initiated, terminated, or interrupted turns. In total, 152 bouts from five mice were analyzed, including left and right turns from each animal, with a median of four step cycles per bout (Figure 8A). Curvature was estimated using the same method employed for the robot and normalized to the hip–shoulder length of each animal, to facilitate comparison between biological and robotic turning. Turning bouts were assigned to curvature quartiles based on normalized curvature (Figure 8B). Linear mixed-effects models with a per-animal random intercept were used to test whether gait asymmetries differed from zero (Figure 8D–I, “Overall”), and whether they differed between curvature quartiles (Figure 8D–I). A random slope of turning direction was included to account for animal-specific left–right biases. Mean forward locomotor speed across bouts was 21.2 cm/s and decreased significantly with increasing curvature (Figure 8C). Because speed covaried with curvature, speed was included as a covariate in analyses in which it significantly affected the gait asymmetry.

**Figure 8.**
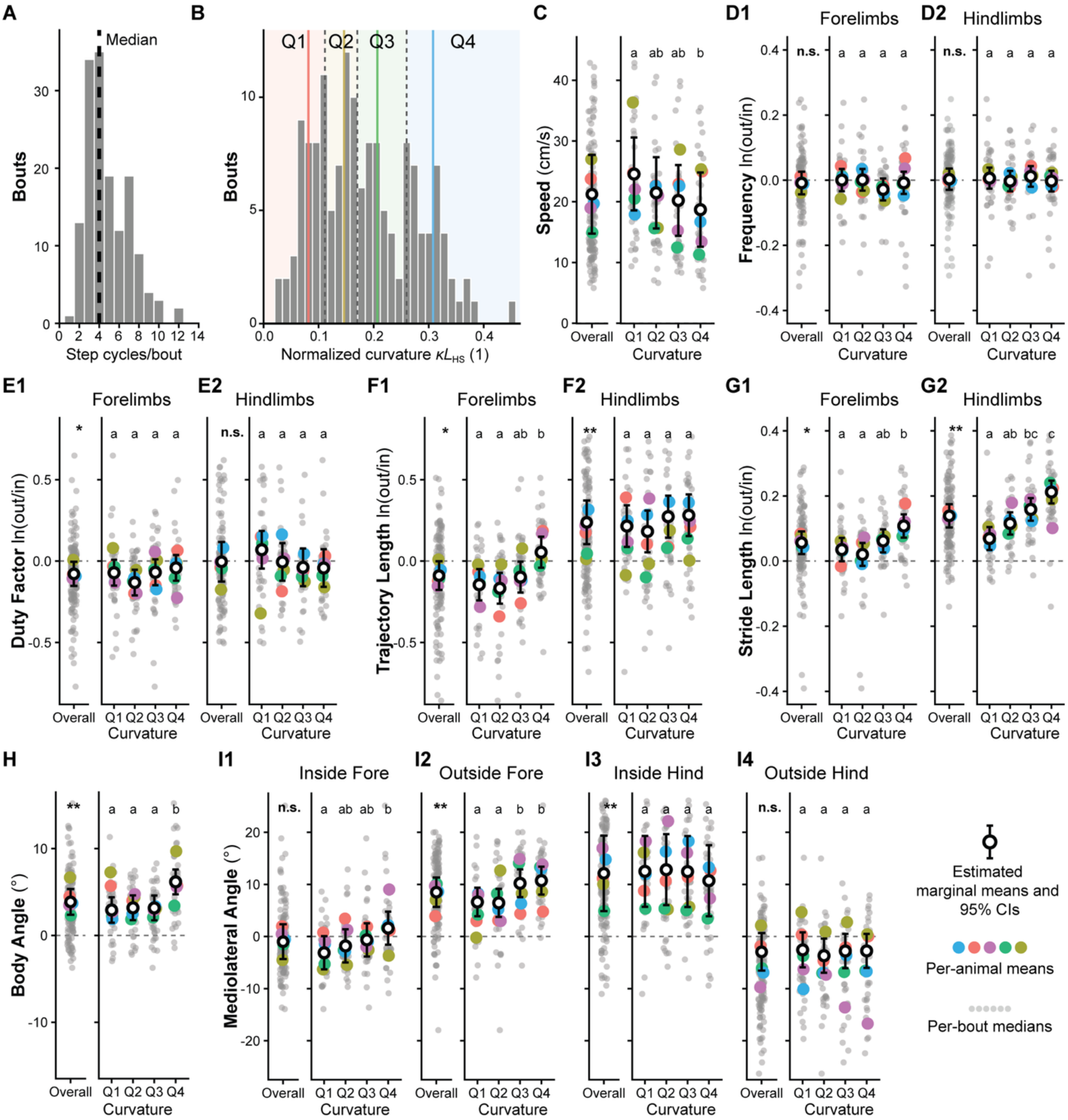
Steady-state turning in mice. **A**. Distribution of the number of step cycles per turning bout. **B**. Distribution of turning curvature normalized to the hip–shoulder length of each mouse. Colored regions denote the curvature quartiles used for subsequent analyses; colored solid lines indicate the median curvature within each quartile and dashed lines indicate quartile boundaries. **C**–**I**. Mixed-effects model analysis. Left subpanels (“Overall”) show the estimated marginal mean across all turning bouts; right subpanels show estimated marginal means for each curvature quartile. Gray points represent individual turning-bout means; colored points represent per-animal means after correction for the direction random effect, and open circles with error bars denote estimated marginal means with 95% confidence intervals. **C**. Locomotor speed (overall: 21.2 [14.8, 27.7] cm/s; curvature: F_3,141.8_ = 3.59, p = 0.015). **D**. Stepping frequency asymmetry (**D1**, fore: overall: –0.01 [–0.04, 0.03], t_2.7_ = -0.84, p = 0.467; curvature: F_3,145.4_ = 0.84, p = 0.473; **D2**, hind: overall: 0.00 [–0.03, 0.04], t_2.7_ = 0.32, p = 0.77; curvature: F_3,145.4_ = 0.25, p = 0.858). **E**. Duty-factor asymmetry (**E1**, fore: overall: -0.08 [-0.15, -0.00], t_3.2_ = -3.24, p = 0.0438; curvature: F_3,144.2_ = 1.25, p = 0.294; **E2**, hind: overall: –0.00 [–0.13, 0.12], t_3.8_ = -0.09, p = 0.931; curvature: F_3,141.5_ = 1.91, p = 0.131). **F**. Trajectory-length asymmetry (**F1**, fore: overall: –0.09 [–0.18, -0.00], t_3.4_ = –3.02, p = 0.049; curvature: F_3,143.3_ = 5.95, p <0.001; **F2**, hind: overall: 0.24 [0.10, 0.37], t_3.5_ = 5.21, p = 0.0091; curvature: F_3,141.4_ = 1.13, p = 0.339). **G**. Stride-length asymmetry (**G1**, fore: overall: 0.06 [0.02, 0.09], t_3.3_ = 4.93, p = 0.0128; curvature: F_3,145.1_ = 6.77, p <0.001; **G2**, hind: overall: 0.14 [0.10, 0.17], t_2.7_ = 13.12, p = 0.0015; curvature: F_3,145.4_ = 15.31, p <0.001). **H**. Body angle (overall: 3.86° [2.38°, 5.35°], t_3.6_ = 7.55, p = 0.0025; curvature: F_3,139.9_ = 9.18, p <0.001). **I**. Mediolateral foot-placement angle (**I1**, inside fore: overall: –0.99° [–4.34°, 2.36°], t_3.9_ = –0.83, p = 0.455; curvature: F_3,141.2_ = 4.25, p = 0.0065; **I2**, outside fore: overall: 8.51° [5.69°, 11.33°], t_3.7_ = 8.66, p = 0.0014; curvature: F_3,140.2_ = 6.64, p <0.001; **I3**, inside hind: overall: 12.13° [4.88°, 19.38°], t_4.0_ = 4.66, p = 0.0098; curvature: F_3,140.7_ = 0.53, p = 0.663; **I4**, outside hind: overall: -2.94° [-6.55°, 0.66°], t_3.2_ = -2.51, p = 0.0817; curvature: F_3,140.3_ = 0.20, p = 0.896). Frequency, duty factor, trajectory length, and stride length asymmetries are expressed as the natural logarithm of the outside-to-inside ratio [ln(out/in)]. Positive forelimb mediolateral angles indicate touchdown toward the turning direction, positive hindlimb mediolateral angles indicate touchdown away from the turning direction, and positive body angles indicate trunk bending toward the turn. Asterisks indicate significance of the overall mean relative to zero (*p < 0.05, **p < 0.01; n.s., not significant). Curvature quartiles with no letter in common differed significantly in Tukey-adjusted pairwise comparisons.

Stepping frequency remained approximately equal in the inside and outside limbs and did not vary with turning curvature in either the forelimbs or hindlimbs (Figure 8D). However, the forelimbs exhibited a small but significant duty-factor asymmetry, with a longer duty factor on the inside forelimb (Figure 8E1), whereas no significant duty-factor asymmetry was detected in the hindlimbs (Figure 8E2). In both the forelimbs and hindlimbs, the magnitude of the duty-factor asymmetry did not differ between curvatures. Thus, temporal gait asymmetries remained negligible during steady-state turning.

Trajectory length (the anteroposterior extent of paw movement in the body frame) showed significant asymmetries. Hindlimbs showed significantly longer trajectory lengths on the outside than the inside of the turn (Figure 8F2), whereas forelimbs exhibited a small but significant asymmetry in the opposite direction, i.e., with longer trajectories for the inside forelimbs (Figure 8F1). Only the forelimb trajectory-length asymmetry was associated with turning curvature, progressively decreasing towards symmetry with increasing curvature. Thus, the hindlimb asymmetry was consistent with the neurorobotic simulations, whereas the opposite direction of the forelimb asymmetry suggests a more complex coordination of forelimb movements in freely moving mice than represented in the model.

In contrast, stride length (the distance between successive paw placements relative to the ground) was consistently greater on the outside than the inside for both forelimbs and hindlimbs, and the asymmetry increased progressively with curvature (Figure 8G). This is consistent with the geometric prediction (Figure 6B) that, when both sides take the same number of steps, stride-length asymmetry is a biomechanical consequence of turning and increases with step width. Accordingly, the larger hindlimb asymmetry compared to forelimb asymmetry likely reflects the greater hindlimb step width.

Mice consistently bent the trunk toward the turning direction, and body bending increased further at the highest curvatures (Figure 8H). Mediolateral foot placement also exhibited clear asymmetries (Figure 8I): the outside forelimb was placed significantly toward the turning direction (Figure 8I2), whereas the inside hindlimb was placed significantly away from the turning direction (Figure 8I3). Interestingly, the inside forelimb did not exhibit a significant overall asymmetry but did show a significant curvature-dependent change in placement (Figure 8I1), whereas neither hindlimb exhibited curvature-dependent changes (Figure 8I3 and 8I4). Thus, consistent with the neurorobotic simulations, mice exhibited progressive body bending together with mediolateral foot placement asymmetries during steady-state turning. The limb-specific pattern of mediolateral foot placement, however, was more nuanced than represented in the model.

Overall, the mouse experiments support several principal findings of the neurorobotic simulations. Temporal gait asymmetries were absent or small and showed little systematic variation with curvature, whereas body bending and spatial gait asymmetries were more pronounced and, for several parameters, varied systematically with turning curvature. Importantly, most observed gait asymmetries had the same direction in mice and the model.

## Discussion

In this study, we used a neurorobotic simulation to determine how left–right asymmetries in locomotor control parameters interact with interlimb coupling, sensory feedback, and body mechanics to generate steady-state turning, i.e. sustained walking along a path of approximately constant curvature. We further tested whether the modeled turning strategies could generate directional turning when implemented in a physical robot. In the simulation, imposing a left-right asymmetry in the intrinsic oscillator frequency produced only weak turning and rapidly destabilized interlimb coordination. Duty-factor asymmetry produced modest turning, whereas target trajectory-length asymmetry and body bending generated substantially tighter stable turns. Mediolateral foot placement, implemented by rotating the target limb trajectories, was the most effective individual strategy and enabled turns ranging from wide arcs to near in-place rotation. Strategies combining multiple control parameter asymmetries improved stability within the simulated model and produced distinct candidate solutions across curvatures (Figure 7).

The mouse data (Figure 8) supported several predictions of the neurorobotic simulation while revealing more differentiated limb-specific features. Stepping frequency did not differ significantly between the inside and outside limbs for either limb pair, consistent with the limited effectiveness of intrinsic-frequency asymmetry as a turning strategy in simulation. Mice showed a small forelimb duty-factor asymmetry, with longer duty factor inside, but no significant hindlimb duty-factor asymmetry. This asymmetry had the same direction as the prescribed duty-factor asymmetry that generated turning in the model. Relatively longer inside stance duration with a shared bilateral rhythm has also been reported in human curved walking and horse circle locomotion (Courtine and Schieppati, 2003; Logan et al., 2023). Outside stride length was greater for both mouse limb pairs and increased with curvature, closely matching the geometric relationship produced by the model (Figure 6B). Mice also bent toward the turning direction and showed limb-specific mediolateral foot-placement asymmetries. However, there were also differences between the model and mice. Hindlimb trajectory length was greater for the outside limbs, matching the direction of the prescribed target trajectory-length asymmetry used to generate turning in the model and selected in stability-optimized solutions at comparable curvatures. In contrast, forelimb trajectory length in mice was slightly greater for the inside limbs and approached symmetry as curvature increased (Figure 8). Further, mice placed only the outside forelimb toward the turn and the inside hindlimb away from it, while placement of the other limbs did not exhibit a strong overall bias. These differences suggest that forelimbs and hindlimbs make distinct contributions to turning in mice that are not fully captured by a rostrocaudally symmetric model. Gruntman et al. (2007) likewise described mouse turning as coordinated opening and closing movements of the diagonal pair of limbs in swing rather than the modeled uniformly rotated limb movements of the two sides. Mice also slowed as curvature increased, in agreement with previous reports of transient turns (Usseglio et al., 2020). In the model, speed remained near baseline at low and moderate curvature (which includes the full range of normalized curvatures of mouse data; Figure 8B) and decreased during tighter turns, despite unchanged baseline speed-related control parameters (Figure 6A). Thus, slowing emerged from the interactions of the imposed turning asymmetries with the controller and body mechanics. The decline in mouse speed likely reflects anticipatory or concurrent volitional speed regulation before or during turns (Pycock, 1980; Walter, 2003; Usseglio et al., 2020), and locomotor speed affects the effectiveness of turning strategies (Pycock, 1980; Walter, 2003; Molkov et al., 2026). Despite these differences, the neurorobotic simulations and mouse observations showed a consistent pattern: spatial control parameter asymmetries were more effective than temporal ones in generating steady-state turning in the model, while spatial gait asymmetries were more pronounced than temporal gait asymmetries in mice.

The modeling results identified rotated mediolateral foot placement as the most effective single control parameter asymmetry for turning. With this asymmetry alone, the simulated robot produced turns ranging from very wide to narrow, including near in-place rotation (Figures 5B,C). Further, all stability-optimized strategies that produced turns with medium to high curvatures (normalized curvature >0.2) incorporated angled mediolateral foot placement (Figure 7B). This model prediction is consistent with observations in mice. Optogenetic stimulation of a subset of pontine reticular nucleus oral part (PnO) neurons can elicit near in-place rotation accompanied by pronounced mediolateral foot placement (Cregg et al., 2024). Natural turning in mice at smaller curvatures also involves asymmetric foot placement (Gruntman et al., 2007; Figure 8).

Body bending was the second most effective individual control parameter asymmetry (Figure 5A). Geometrically, it achieves a similar effect to rotated mediolateral foot placement by introducing a relative rotation between forelimb and hindlimb trajectories. Mice also bend towards the turn (Figure 8H; Walter, 2003), as do horses (Byström et al., 2021), and control of lateral bending has been implicated in the control of directional changes in lamprey (Saitoh et al., 2007) and fish (Huang et al., 2013; Thiele et al., 2014). Importantly, unilateral activation of Chx10^+^ neurons in the gigantocellular nucleus (Gi), which have been implicated in controlling locomotor asymmetries and turning, can cause ipsilateral contraction of axial muscles and bend the trunk and neck (Cregg et al., 2020; Usseglio et al., 2020). Thus, active body bending provides a plausible and potentially effective route for descending control of turning.

Although mediolateral foot placement alone spanned the modeled curvature range, turning strategies combining control parameter asymmetries produced smaller margins of stability and therefore greater stability than the single-parameter strategies (Figure 7C). The individual control parameter asymmetries approached different limits: loss of coordination, limb interference, or premature touchdown. Combining control parameter asymmetries likely distributed turning demands and allowed individual control asymmetries to contribute at curvatures where they would be disruptive when used alone (Molkov et al., 2026). Strategy composition also changed with curvature: wide turns used small control parameter asymmetries in duty factor and trajectory length; intermediate turns increasingly recruited trajectory length asymmetry and then forelimb foot placement; and tight turns relied mainly on body bending and coordinated forelimb and hindlimb placement. Mouse recordings also revealed multiple concurrent gait asymmetries (Figure 8), although these do not establish which control asymmetries were combined. The relatively narrow curvature range in mice (*κL*_HS_≲0.4; Figure 8B) also limited comparisons with the changes in control combinations identified across the broader simulated range (*κL*_HS_≲3; Figure 7B). Exact combinations likely depend on robot geometry, controller assumptions, and other task demands, but the general prediction is that stable turning benefits from coordinated combinations of feedforward locomotor control asymmetries that vary with turning demands.

Intrinsic-frequency asymmetry was a poor strategy for generating steady-state turning (Figure 4A). Interestingly, the weak turning it generated was toward the side with the higher intrinsic frequency. At larger asymmetries, the unequal drives overwhelmed left–right coupling, causing phase drift that allowed bilateral swing phases to overlap, compromising support (Figure 4A). Coupling of the oscillators promotes phase locking but neither prevents overlapping flexion phases nor reorganizes support when the two sides take different numbers of steps. In contrast, split-belt experiments in spinalized cats demonstrated that spinal circuits can coordinate different left–right stepping frequencies, manifesting as 1:N stepping relationships with non-overlapping swing phases (Forssberg et al., 1980; Frigon et al., 2017). Similarly, asymmetric optogenetic stimulation of spinal V3 interneurons produced additional flexor bursts on one side while preserving reciprocal left–right flexor activity (Danner et al., 2019). These findings suggest that spinal circuits possess mechanisms for coordinating asymmetric rhythms that are not represented in our controller. Thus, this controller limitation should not be interpreted as evidence that temporal control is irrelevant to all turns. Natural turning can involve abrupt changes in direction and adjustments in speed and stepping pattern (Pycock, 1980; Walter, 2003; Gruntman et al., 2007; Usseglio et al., 2020). Such transient turns could involve unequal numbers of steps on the two sides, even though stepping frequency did not show significant asymmetry between inside and outside limbs during the steady-state turns of mice analyzed here. Our conclusion is therefore that intrinsic-frequency control parameter asymmetry is a poor single-parameter strategy for steady-state turning in this controller; it may nevertheless become important for transient, gait-changing, or recovery maneuvers.

An important implication of our simulations is that the gait asymmetries observed during turning do not necessarily identify which aspects of neural control are modulated asymmetrically. In the model, asymmetric control inputs interact with interlimb coupling, sensory feedback, and biomechanics to generate the observed gait asymmetries. Consequently, a given imposed locomotor control asymmetry produced multiple gait asymmetries, while the same observed gait asymmetry could arise from different underlying control asymmetries. For example, all modeled control parameter asymmetries affected interlimb coordination and stance timing to varying degrees (Figures 4 & 5) and generated almost identical outside–inside stride-length asymmetries over their overlapping curvature ranges (Figure 6B). Similarly, in biological systems, locomotor behavior emerges through interactions among descending commands, spinal circuitry, sensory feedback, and biomechanics (Rossignol et al., 2006; Kiehn, 2016; Frigon et al., 2021). Interpreting observed gait asymmetries therefore requires considering the integrated neuromechanical system rather than individual behavioral measures in isolation.

The greater effectiveness of spatial compared to temporal control parameter asymmetries allows us to speculate about possible spinal targets of descending turning commands. Rhythm-generating circuits control locomotor oscillations and the timing of flexion-extension transitions, whereas pattern-forming and limb-specific premotor circuits shape motoneuron activation patterns (Rybak et al., 2006, 2015; McCrea and Rybak, 2008; Aoi et al., 2013; Danner et al., 2016) and therefore more directly affect limb movement direction and amplitude. Our results raise the possibility that descending turning commands preferentially engage pattern-forming, premotor, and axial circuits asymmetrically, rather than acting primarily through asymmetric modulation of rhythm-generating circuits. Natural turning usually involves transient episodes and is accompanied by an initial slowdown, which could additionally involve bilateral modulation of drive to the rhythm-generating circuits. Consistent with this possibility, Chx10^+^ Gi reticulospinal neurons provide graded lateralized commands for turning under unilateral stimulation, accompanied by a reduction in locomotor speed (Cregg et al., 2020, 2024; Usseglio et al., 2020), whereas bilateral stimulation can slow or arrest locomotion (Bouvier et al., 2015). Neuromechanical models incorporating explicit brainstem-spinal locomotor circuitry (Danner et al., 2017; Ausborn et al., 2019; Zhang et al., 2022) integrated with a more realistic musculoskeletal system (Ausborn et al., 2021; Ramalingasetty et al., 2021, 2024; Kim et al., 2022) could help identify how descending turning commands interact with spinal circuitry, sensory feedback, and biomechanics to generate turning. Incorporating active speed regulation would extend this analysis to transient turns.

## Methods

### Robot model

A custom quadrupedal robot was developed consisting of four identical limbs and an actively bendable spine (Figure 1). Each limb contained three joints: two proximal joints at the hip/shoulder for abduction/adduction and flexion/extension, and a distal joint for flexion/extension of the shank connected to the foot. The spine contained a single joint enabling mediolateral bending. The feet were modeled as spherical contact elements for ground interaction. Joint actuation was implemented using position control with proportional–derivative (PD) feedback, with gains set to *K*_*p*_ = 0.1 and *K*_*d*_ = 0.8, and actuator torque limits of *τ*_*max*_ = 2 Nm. The robot had a mass of 3.284 kg. Key geometric parameters, including body length, limb length, hip height, and mediolateral limb spacing, are summarized in Figure 1. Segmental masses and inertial properties in simulation were derived from the CAD of the physical robot. Complete geometric and inertial specifications are provided in the URDF (see GitHub).

### Simulation environment

All simulations reported in this study were performed using the PyBullet physics engine (Coumans and Bai, 2016). The simulated robot reproduced the geometry, mass distribution, and joint structure of the physical robot and is described in a robot description format URDF (https://github.com/dannerlab/turning-robot/blob/main/robot_model/robot_with_collisions.urdf). Numerical integration of the physics simulation was performed at 240 Hz with 1000 solver iterations for contact resolution. Foot–ground interaction was modeled using a Coulomb friction model with coefficient *μ* = 0.3. Dynamics of the phase oscillators were numerically integrated using a forward Euler integration scheme at the same timestep as the physics simulation. At the beginning of each simulation, the robot was supported and gradually released to allow a smooth transition into steady-state locomotion and avoid transient instabilities. All simulations, data processing and analysis were performed in Python (3.12.1). Source code and configuration files for the simulations can be found online at https://github.com/dannerlab/turning-robot

### Rhythm generation: Coupled phase oscillators and interlimb coordination

Rhythm generation and interlimb coordination were modeled using four coupled phase oscillators, one per limb. Interlimb coupling terms represented commissural (left–right), homolateral (fore–hind), and diagonal interactions (Figure 1A), enabling phase relationships characteristic of quadrupedal gaits. The oscillator dynamics followed the formulation described in Molkov et al. (2015):

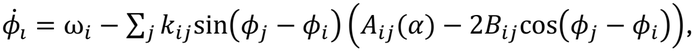

where *ϕ*_*i*_ and *ω*_*i*_ were the phase and intrinsic frequency of oscillator *i*, and *k*_*ij*_ the coupling strength between oscillators *i* and *j*. The coupling strengths were parameterized as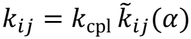, where *k*_cpl_ is a global coupling gain and 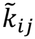 specifies the relative strength of each interaction. The coefficients *A*_*ij*_ and *B*_*ij*_ shape the coupling function and determine the stability of specific phase-locked solutions. The coefficients depended on the type of interlimb connections, as follows.

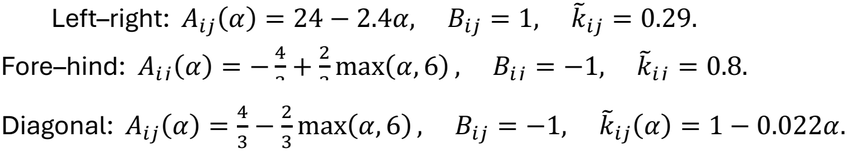

The scalar parameter *α* controls the coupling regime through its effects on *A*_*ij*_ and the diagonal relative coupling strength. Varying *α* allows the coupled oscillator system to admit stable solutions corresponding to canonical quadrupedal gaits of walk (lateral- and diagonal sequence), trot, gallop, and bound, as well as transitions between them. In this study, *α* was not varied during simulations but, together with *k*_cpl_, served to define the coupling regimes and strengths available to the optimizer.

### Duty Factor

The feedforward duty-factor parameter (*d*_*f*_) defines the fraction of the oscillator phase cycle allocated to the stance portion of the target foot trajectory. To implement this control, the oscillator phase *ϕ* ∈ [0,2*π*) was reparameterized using a nonlinear phase transformation:

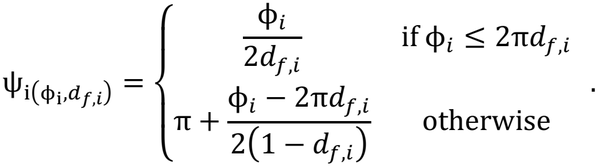

The transformed phase ψ was used to drive the foot trajectory generator, with ψ ∈ [0, π) corresponding to stance and ψ ∈ [π, 2π) to swing. For convenience, phase was normalized as 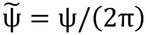, yielding 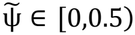 for stance and 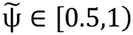 for swing. The prescribed parameter *d*_*f*_ is distinct from the measured duty factor, defined as the fraction of stride duration spent in ground contact, because coupling, sensory feedback, and body mechanics can alter phase progression and contact timing.

### Foot trajectory planning and inverse kinematics

The normalized transformed phase 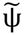 was used to drive foot trajectories in the local limb frame (Figure 1B,C). The foot position was defined as a 3D vector 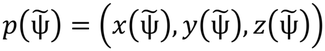. During stance, the foot followed a linear trajectory in the anteroposterior direction with *z* = 0, extending from +*L*/2 (forward) to −*L*/2 (backward), where *L* is the prescribed anteroposterior excursion of the target foot trajectory before mediolateral rotation. The stance trajectory was parameterized as

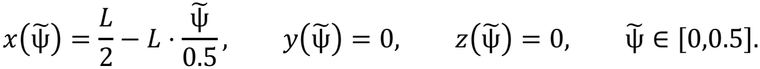

During swing 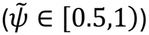, the foot followed a smooth trajectory to ensure ground clearance and repositioning. The trajectory was defined by a Bézier curve describing the foot position, with ten (*n* = 9) control points *P*_*k*_ = (*x*_*k*_, *y*_*k*_, *z*_*k*_),

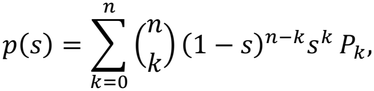

where 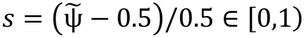. The control points were chosen such that the trajectory connects smoothly from (−*L*/2,0,0) to (*L*/2,0,0). Vertical motion was generated by assigning positive z-coordinates to intermediate control points, with the maximum height set by *H* (Figure 1B).

Mediolateral foot placement was implemented by rotating the full trajectory *p* in the horizontal plane by an angle θ, defined relative to the anteroposterior axis (Figure 1C). The resulting foot positions in the local limb frame mapped to joint angles via analytical inverse kinematics and these joint angles were tracked using position-controlled motors.

### Phase-dependent sensory feedback

Two biologically inspired sensory feedback mechanisms modulated oscillator phase progression in a phase-dependent manner (Fujiki et al., 2019; Kim et al., 2022) (Figure 2). The first pathway was based on limb (hyper-)extension at the proximal joint (hip/shoulder) and primarily acted during stance, accelerating phase progression when the limb became sufficiently extended and promoting the transition from stance to swing (Figure 2A). The second pathway was based on limb loading, measured via the vertical ground reaction force (GRF), and slowed phase progression during stance when the limb was heavily loaded, delaying the stance-to-swing transition, while unloading facilitated progression toward swing (Figure 2B).

Joint angles γ_*i*_ and vertical GRFs *F*_*N,i*_ were obtained directly from the physics simulator (PyBullet). Both feedback pathways were implemented as thresholded, piecewise linear functions of the respective sensory signals, scaled linearly from 0 to 1 between threshold and saturation. Angle feedback was activated when γ_*i*_ exceeded a threshold γ_thr_, increasing linearly to 1 at γ_max_, while load feedback followed the same formulation using *F*_*N,i*_, *F*_*N,thr*_, and *F*_*N,max*_.

The influence of both feedback pathways was further modulated by phase-dependent gain profiles defined over the normalized locomotor phase 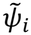 (Figure 2A2,B2). Angle feedback acted exclusively during stance 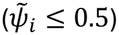 with gain that decreased linearly from *k*_*γ*_ at onset of stance to 0 at the end of stance. Load feedback exhibited phase-dependent effects, delaying phase progression during stance and advancing it during swing, with gains *k*_*F*1_ and *k*_F2_, respectively. Within each phase, the magnitude of load feedback was inactive during the first 20% of the phase and then varied linearly with 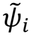 : during stance, the magnitude decreased from 0 to −*k*_F1_, whereas during swing it decreased from *k*_F2_ to 0 (Figure 2B2). Separate gain parameters were used for forelimbs and hindlimbs.

The resulting phase dynamics for oscillator *i* were given by:

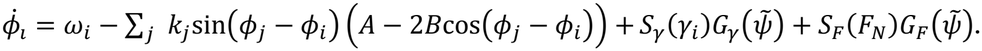

where *S*_*γ*_ and *S*_*F*_ denote the sensory-dependent feedback magnitudes, and *G*_*γ*_ and *G*_*F*_ the corresponding phase-dependent gain functions (Figure 2A2,B2).

To ensure physically meaningful behavior, phase progression was constrained to be non-negative,

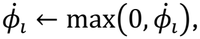

preventing reversal of the limb trajectory. Feedback threshold (*γ*_thr_, *γ*_max_, *F*_*N,max*_) and gain (*k*_*γ*_, *k*_F1_, *k*_F2_) parameters were included in the optimization, with separate values for forelimbs and hindlimbs. *F*_*N,thr*_ was set to 0 and not optimized.

### Optimization

To identify parameter values *χ* that produced stable (straight) forward locomotion under symmetric conditions, we employed Multi-Objective Covariance Matrix Adaptation Evolution Strategy (MO-CMA-ES) (Hansen et al., 2003; Voß et al., 2010), implemented using the DEAP framework (v1.4.1). Each candidate solution was evaluated over 100 s of simulated locomotion following removal of initial body support. To promote robustness, external perturbation forces were applied continuously to the robot base, with direction evolving as angular diffusion in the sagittal (x–z) plane of the robot (fore–hind and vertical axes), modeled as Brownian motion of a single angle with diffusion coefficient σ = 2 rad s^−1/2^ (wrapped modulo 2π). Force magnitude followed a nonnegative Ornstein–Uhlenbeck process (θ = 4 N, κ = 3 s^−1^, σ = 0.5 N s^−1/2^, Δ*t* = 1/240 s), yielding unbiased variation of perturbation directions and temporally correlated fluctuations in force amplitude.

The optimization minimized four objectives simultaneously: negative forward velocity (*J*_vel_), mechanical effort (*J*_mom_), swing-phase ground contact (*J*_GRF_), and rotational instability of the base (*J*_w_). Forward velocity was maximized by minimizing the negative mean base velocity in the horizontal plane. Mechanical effort was quantified as the sum of absolute joint moments and actuator torques. Swing-phase ground contacts were quantified as the sum of ground reaction forces occurring within the window spanning 20%–80% of the swing phase 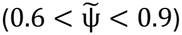, discouraging foot dragging. Rotational instability was quantified as the time integral of the base angular velocity magnitude.

Constraint violations were incorporated as penalty terms added equally to each objective. The resulting objective vector was given by

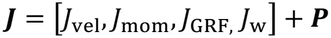

where ***P*** = (*P*_bounds_ + *P*_fall_ + *P*_dist_)[1,1,1,1] denotes the vector of penalty terms applied identically to each objective.

Parameter bounds were enforced using the sum of per-parameter quadratic penalties when values exceeded their allowed ranges. For parameters with only a lower bound *L*_*i*_:

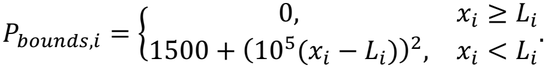

For parameters with both lower *L*_*i*_ and upper bounds *U*_*i*_, the penalty was applied symmetrically about the midpoint 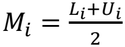:

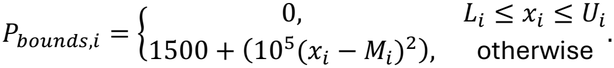

A falling penalty *P*_fall_ was applied when any part of the robot other than the feet contacted the ground. The penalty decreased linearly with forward distance traveled before the fall:

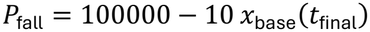

where *x*_base_(*t*_final_) is the forward position of the base at the moment of falling.

Finally, a distance penalty *P*_dist_ ensured the robot traveled a minimum forward distance *d*_min_ during each trial:

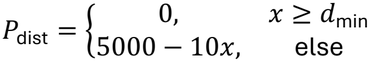

The optimization was run with a parent population size of 32 and the 1+1 update rule (Voß et al., 2010). The goal was not to characterize the Pareto front, but to identify a parameter set that produced stable, straight forward locomotion. After 1100 generations, a solution was selected that exhibited no penalties or constraint violations and no swing-phase ground contact forces (P=0; J_GRF_=0), indicating stable, physically consistent locomotion without foot dragging. Among such feasible solutions, we chose a representative parameter set with intermediate values of the remaining objectives (forward velocity, mechanical effort, and rotational stability), avoiding extreme trade-offs.

The resulting objective values were *J*_vel_ = −0.37, *J*_mom_ = 11.28, *J*_GRF_ = 0, *J*_w_ = 0.14. Optimized parameters and their bounds (min, max): α = 7.395 (5.0, 8.0), 1/*k*_cpl_ = 3.14 (min = 0.1), *ω*/(2*π*) = 1.991 Hz (0.1 Hz, 2.0 Hz), *d*_*f*_ = 0.698 (0.4,0.7), *L* = 12.99 cm (1 cm, 13 cm), *H* = 2.52 cm (2.5 cm, 9 cm), *γ*_thr_ = 0.66 rad (-0.01, π/2), *k*_*γ,f*_ = 0.53 (min = 0), *k*_*γ,h*_ = 0.72 (min = 0), *F*_*N,max*_ = 5.54 N (min = 0.01 N), *k*_*F*,1,*f*_ = 3.47 (min = 0), *k*_*F*,1,*h*_ = 7.40 (min = 0), *k*_*F*,2,*f*_ = 0.45 (min = 0), *k*_*F*,2,*h*_ = 3.37 (min = 0).

### Asymmetries for turning

To generate turning, left–right asymmetries were introduced into selected locomotor control parameters starting from the optimized symmetric locomotion regime. Asymmetries in intrinsic oscillator frequency ω, duty factor *d*_*f*_, and trajectory length *L* were defined using a logarithmic left–right ratio

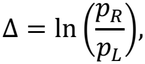

where *p*_*L*_ and *p*_*R*_ denote the parameter values for the left and right sides, respectively. For a given baseline value *p*_0_, asymmetry was implemented as

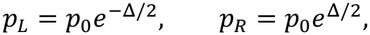

ensuring symmetric scaling about the baseline.

In contrast, asymmetries in mediolateral foot placement and body bending were introduced by directly varying the corresponding angles. Mediolateral foot placement was controlled by rotating limb trajectories by angles θ_f_ and θ_h_ in the horizontal plane (Figure 1C), and body bending was implemented as a relative rotation between fore and hind body segments (*θ*_*b*_; Figure 1D). Asymmetries were applied either to all limbs, to forelimbs only, or to hindlimbs only, depending on the condition tested, while non-modulated limbs retained their baseline values.

### Parameter sweeps and evaluation

For each control parameter, asymmetries were systematically varied to quantify their effect on steady-state turning. Log-ratio asymmetries (Δ) were incremented in steps of ±0.005, whereas angular parameters (θ_*f*/*h*/*b*_) were varied in steps of ±1°. Sweeps were performed in both directions, corresponding to leftward and rightward turning. Leftward and rightward turns were pooled by expressing control parameter asymmetries relative to the turning direction and reporting turning curvature as an unsigned magnitude. Inside and outside limbs were identified from the direction of each turn before pooling. Intrinsic-frequency and duty-factor asymmetries were plotted as ln(inside/outside), whereas trajectory-length asymmetry was plotted as ln(outside/inside). Body-bending and mediolateral foot-placement angles were plotted as absolute magnitudes.

For each asymmetry level, locomotion was simulated for 50 s plus a small random duration (variance 0.5 s) to avoid phase-locking artifacts. Turning curvature and margin of stability were computed from the final 25 s of each simulation to ensure steady-state behavior. Each sweep was repeated 10 times, and results are reported as mean ± standard deviation. Variability across repetitions was typically negligible due to the high reproducibility of the simulations. Sweeps were continued until failure of locomotion, defined as any ground contact occurring during the central 20%–80% of swing phase.

### Simulation data analysis

Stance diagrams were constructed from binary foot–ground contact signals, with stance onset defined as the time of initial contact. To reduce misclassifications, contact signals were processed using a debouncing (temporal hysteresis) filter requiring 8 consecutive samples (corresponding to ∼33 ms at 240 Hz) to confirm touchdown and liftoff transitions. Interlimb phase differences were computed from stance onset timings and expressed relative to the left hindlimb (reference limb). Phase differences were normalized by the stride period of the reference limb, yielding phase values in [0,1], where 0 and 1 correspond to synchronous stance onset. Forward velocity was computed as the mean body-heading projection of the base velocity over the steady-state evaluation window. Stride length was defined as the ground-frame distance between consecutive touchdowns of the same foot. Limbs were classified as inside or outside according to the direction of the turn. Data were pooled across strategies and limb pairs for geometric analyses and model fitting, with parameters estimated using least-squares regression.

#### Turning curvature

Turning curvature *κ* was defined as the inverse radius *R* of the circular arc traced by the robot during steady-state locomotion. The radius was estimated from the chord length between the initial and final base positions and the accumulated change in yaw angle |Δθ_yaw_|:

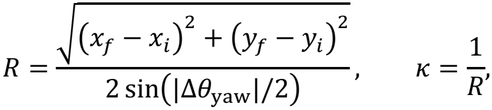

where (*x*_*i*_, *y*_*i*_) and (*x*_*f*_, *y*_*f*_) are the initial and final base positions of the robot. For trials with large heading changes (|Δθ| > *π*), the radius was directly computed from the diameter *d*, estimated by the chord length computed between positions separated by a yaw change of *π* (i.e., half a revolution). The curvature was generally reported in normalized form *κL*_*HS*_, where *L*_*HS*_ is the hip-shoulder separation.

#### Margin of stability

Dynamic stability was quantified using a modified margin of stability (MoS), defined as the mean excursion of the extrapolated center of mass (*X*_xCoM_) beyond the boundary of the base of support (BoS) over the analysis period. At each time point, the contribution to MoS was set to zero when *X*_xCoM_ lay within or on the BoS and was equal to its distance from the nearest BoS boundary only when *X*_xCoM_ lay outside the BoS:

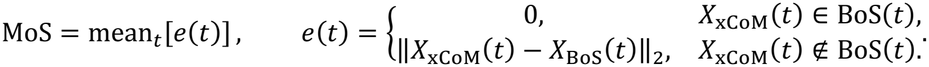

Here, *X*_BoS_(*t*) denotes the position of the closest point on the BoS boundary at time *t*, and ‖⋅‖_2_ denotes Euclidean distance in the horizontal plane. Lower MoS values indicate smaller average excursions outside the BoS; a value of zero indicates that the extrapolated center of mass remained within or on the BoS throughout the analysis period.

The extrapolated center of mass is defined as

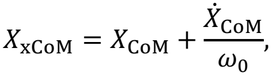

where *X*_*CoM*_ and 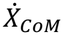 are the position and velocity of the center of mass in the horizontal plane. The natural frequency of the system is approximated as

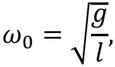

where 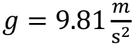 is the acceleration due to gravity and *l* = 12 cm is the limb height of the robot, defined as the hip/shoulder height including the radius of the foot contact sphere (Figure 1B shows the height of the sphere center, 10 cm).

### Generation of turning solutions across target turning radii using a decomposition-based evolutionary strategy

To systematically generate steady-state turning solutions across a controlled range of target turning radii/curvatures that use a combination of control parameter asymmetries to improve locomotor stability, we extended the MO-CMA-ES framework with a decomposition-based selection strategy inspired by MOEA/D (Zhang and Li, 2007). In MOEA/D, a multi-objective problem is decomposed into scalar subproblems each associated with a fixed preference vector targeting a specific region of the objective space. Here, each subproblem corresponded to a fixed target turning radius, with one parent slot in the population assigned to each target.

Target radii *R*_target,*i*_ were distributed on a geometrically spaced grid of the form *R*_target,*i*_ = 2^*i*/8^ for integer *i ∈* [- 32, 31], yielding 64 target radii bins spanning approximately [2^−4^, 2^31/8^] m, corresponding to target curvatures from approximately 0.068 to 16 m^-1^. Proximity of solution *j* to target *i* was then measured as the absolute log_2_-ratio Δ_*i,j*_ = |log_2_(*R*_actual,j_/*R*_target,i_)|. Each target radius defines a bin in log-space bounded by midpoints to adjacent radii. A solution was considered to match a target radius if Δ_*i,j*_ ≤ *R*_bin_, where *R*_bin_ = 1/16 corresponds to half the spacing between adjacent radii in log_2_-space. Solutions outside this interval incurred a radius error penalty.

Each target radius was assigned a parent solution. At each generation, all offspring competed for all target bins. For a given bin *i* with target *R*_target,*i*_, all candidates—comprising the offspring and the current parent— were evaluated using a scalar objective function *J*_grid,*i,j*_. The best performing candidate (lowest score) replaced the parent for that bin. This decomposition enables solutions to specialize toward different radii while sharing information across the population.

The objective function consisted of a base objective applied to all solutions, and an additional radius error penalty applied when a solution fell outside the bin of a target radius. The base function was defined as:

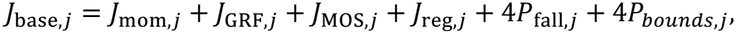

where *J*_MOS_ = MoS. *J*_reg_ is a sparsity-promoting regularization term based on a normalized *L*_0.5_-type penalty

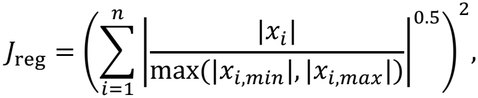

where *x*_*i*_ denotes the *i*-th control-asymmetry parameter, and *x*_*i,min*_ and *x*_*i,max*_ are its lower and upper optimization bounds, respectively.

For solutions outside a bin (Δ_*i,j*_ > *R*_bin_), a log-scale radius error term was added to the objective function for the specific solution-bin pair

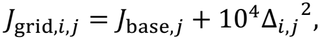

whereas if the solution falls within the bin, the objective was reduced to *J*_grid,*i,j*_ = *J*_base,*j*_.

The optimization was performed over a set of feedforward control parameters specifying body bending angle θ_*b*_ ∈ [0°, 20°], forelimb and hindlimb mediolateral foot placement angles θ_f_ ∈ [0°, 90°] and θ_h_ ∈ [0°, 90°], duty factor asymmetry (log inside/outside) Δ_*df*_ ∈ [0,0.18], and trajectory length asymmetry (log outside/inside) Δ_*L*_ ∈ [0,0.9]. Optimized solutions for each target radius/curvature are shown in Figure 7.

To identify common combinations of control asymmetries, optimized parameter sets across target radii were clustered using HDBSCAN with cosine distance as the similarity metric. Clustering was performed on normalized parameter vectors, grouping solutions based on relative contributions of individual control variables rather than absolute magnitudes.

### Experimental methods and analysis

For experiments in behaving mice, C57BL6/J wild-type mice were obtained from Janvier Labs (Le Genest-Saint-Isle, France). Animals were group-housed with free access to food and water in controlled temperature conditions and exposed to a conventional 12-h light/dark cycle. Experiments were performed on five female mice at 5 months of age. All procedures were approved by the local ethics committee (Comité d’éthique en Expérimentation Animale, CEEA #59, authorization 2025-020518446584), and conducted in accordance with EU Directive 2010/63/EU. Mice were anesthetized with 4% isoflurane and shaved at the marker attachment sites. Infrared-reflecting hemispherical markers (3 mm diameter, Qualisys) were glued to the skin along the dorsal midline over the cervical, thoracic (at the apex of the thoracolumbar kyphosis in the prone position), and lower lumbar spine (at the level of the iliac crests), and at the base of the tail, as well as bilaterally over the hips, shoulders, and distal ends of the forepaws and hindpaws. Following recovery from anesthesia, mice were placed on elevated circular runways 8 cm wide, with inner diameters of 42, 52, 60, 72, and 80 cm, to facilitate spontaneous locomotion at different curvatures.

Three-dimensional marker positions were recorded at 150 Hz using ten infrared cameras (Miqus M5, 4 MP, Qualisys) evenly distributed around the runway and inclined approximately 45° relative to the horizontal plane. Recordings lasted approximately 45 minutes and were acquired using Qualisys Track Manager (QTM, v2024.1, Qualisys). A top view, visible-light camera was used to review the recording and identify periods of stable locomotion. After the recording, mice were briefly anesthetized to remove the markers and returned to their home cages. Turning bouts were manually identified by reviewing the overhead video recordings. To approximate steady-state turning, only bouts of uninterrupted locomotion were included. Periods during which mice initiated, terminated, changed turning direction, or interrupted a turn were excluded. For each selected bout, the marker-based mouse skeleton was reconstructed semiautomatically in QTM and three-dimensional marker position exported to MATLAB (MathWorks®; R2024a version) for kinematic analysis.

Turning curvature was calculated for each bout using the same method as for the neurorobotic simulations and normalized by multiplying it by the mean hip–shoulder distance of each animal, averaged across sides and recordings. All limb-specific parameters were calculated for each step and each limb before taking the median across all steps within a turning bout. Stepping frequency was calculated from consecutive touchdown times. Duty factor was computed as stance duration divided by stride duration (stance + swing). Trajectory length was defined as the displacement of the paw from touchdown to liftoff in body-centered coordinates. Separate coordinate frames were defined in the horizontal plane for the forelimbs and hindlimbs, with origins at the midpoints between the left and right shoulder and hip markers, respectively. In each frame, the mediolateral axis was defined by the line connecting the corresponding pair of markers, and the anteroposterior axis was perpendicular to it. Mediolateral foot-placement angle was quantified as the arctangent of the slope obtained by regressing mediolateral paw position against anteroposterior paw position during stance in the corresponding body-centered coordinate frame. Stride length was calculated as the distance between consecutive touchdown positions of the same limb in laboratory coordinates. Bout-level median body and mediolateral foot-placement angles were analyzed directly, whereas median temporal and spatial limb parameters were used to calculate the outside-to-inside logarithmic ratios.

To facilitate comparison across left and right turns, all variables were expressed relative to the turning direction. For temporal and spatial limb asymmetries (stepping frequency, duty factor, trajectory length, and stride length), values were calculated as the natural logarithm of the outside-to-inside ratio, ln(outside/inside), such that positive values indicate larger values for the outside limb and negative values indicate larger values for the inside limb. Body angle was defined as the angle between the cervical, thoracic, and lumbar spine markers, with positive values indicating body bending toward the turning direction. Mediolateral foot-placement angles were measured relative to the anteroposterior body axis. Angle signs were defined consistently with the neurorobotic simulations (Figure 1C), such that positive forelimb angles indicate touchdown toward the turning direction, whereas positive hindlimb angles indicate touchdown away from the turning direction.

Statistical analyses were performed in R (v4.6.0). Linear mixed-effects models were fit using the lme4 and lmerTest packages to quantify gait asymmetries and their dependence on turning curvature. Animal identity was included as a random intercept with a random slope for turning direction to account for animal-specific left–right biases. Turning-curvature quartile was included as a fixed effect. Model selection began with forward speed as a covariate, which was retained only when significant. Model assumptions were evaluated using DHARMa. Overall asymmetries were assessed by testing the estimated marginal mean across curvature quartiles against zero, whereas curvature effects were evaluated using omnibus F-tests (joint_tests, emmeans) followed by Tukey-adjusted post hoc comparisons where appropriate. Estimated marginal means and 95% confidence intervals are reported throughout. Statistical significance was defined as *p* < 0.05.

## Acknowledgements

This study was supported in part by NIH grants R01NS112304, R01NS115900, R01NS110550, and R01NS130799; NSF CRCNS/DARE grant 2113069; JSPS KAKENHI Grant JP19KK0377; JST FOREST grant JPMJFR2021; and Agence Nationale de la Recherche ANR-21-NEUC-0001.

## Videos

**Video 1. Simulated locomotion with intrinsic oscillator-frequency asymmetry**. Simulation with a left–right asymmetry in intrinsic oscillator frequency set to 80% of the maximum asymmetry before failure. Each ground-plane grid square measures 20 × 20 cm. Playback is at half speed (0.5× real time).

**Video 2. Simulated locomotion with duty-factor asymmetry**. Simulation with a left–right asymmetry in prescribed duty factor set to 80% of the maximum asymmetry before failure. Each ground-plane grid square measures 20 × 20 cm. Playback is at half speed (0.5× real time).

**Video 3. Simulated locomotion with foot trajectory length asymmetry**. Simulation with a left–right asymmetry in prescribed foot-trajectory length set to 80% of the maximum asymmetry before failure. Each ground-plane grid square measures 20 × 20 cm. Playback is at half speed (0.5× real time).

**Video 4. Simulated locomotion with lateral body bending**. Simulation with prescribed body bending angle of 22°, corresponding to 80% of the maximum angle before failure. Each ground-plane grid square measures 20 × 20 cm. Playback is at half speed (0.5× real time).

**Video 5. Simulated locomotion with mediolateral foot-placement**. Simulation with prescribed foot trajectories rotated in the horizontal plane set to 80% of the maximum angle, with forelimb trajectories directed toward the inside of the turn and hindlimb trajectories toward the outside. Each ground-plane grid square measures 20 × 20 cm. Playback is at half speed (0.5× real time).

**Video 6. Steady-state turning with optimized combinations of control asymmetries**. Representative simulations from each of the four clusters identified in Figure 7B, illustrating distinct combinations of control asymmetries at different target curvatures. Each example is shown from multiple viewpoints, with the target curvature and cluster indicated. Each ground-plane grid square measures 20 × 20 cm. Playback is at half speed (0.5× real time).

**Video 7. Turning with time-varying control parameter asymmetries**. Simulation of the model navigating around obstacles using time-varying combinations of control asymmetries selected from steady-state optimized solutions. On-screen indicators show the signed normalized curvature and the prescribed control parameters as the robot changes turning direction and sharpness. Each ground-plane grid square measures 20 × 20 cm. Playback is real-time speed (1×).

**Video 8. Spatial control parameter asymmetries tested on a physical robot**. Recordings of a physical robot with imposed control asymmetries in trajectory length, body bending, or mediolateral foot placement, demonstrating turning in directions consistent with the simulation.

